# A benchmark of general language models on raw scientific records

**DOI:** 10.64898/2026.12.18.775015

**Authors:** Hanna Liu, Carl Ma, Kelvin Mo, Zihuai He, Luna Lyu, Lucas Paulo de Lima Camillo, Jacob Edelson, Tianze Wang, Minghao Guo, Le Cong, Eric D. Sun, Hannele Ruohola-Baker, Vadim N. Gladyshev, James Zou, Tony Wyss-Coray, Kejun Ying

**Affiliations:** Massachusetts General Hospital, Boston, MA, USA; Biophysics Program, Stanford University, Stanford, CA, USA; Program in Biological and Biomedical Sciences, Harvard Medical School, Boston, MA, USA; Department of Neurology and Neurological Sciences, Stanford University School of Medicine, Stanford, CA, USA; Stanford Center for Biomedical Informatics Research, Department of Medicine, Stanford University School of Medicine, Stanford, CA, USA; Institute for Computational and Mathematical Engineering, Stanford University, Stanford, CA, USA; School of Clinical Medicine, University of Cambridge, Cambridge, UK; Institute for Stem Cell and Regenerative Medicine, University of Washington, Seattle, WA, USA; Paul G. Allen School of Computer Science & Engineering, University of Washington, Seattle, WA, USA; Computer Science and Artificial Intelligence Laboratory, Massachusetts Institute of Technology, Cambridge, MA, USA; Department of Pathology, Stanford University School of Medicine, Stanford, CA, USA; Department of Genetics, Stanford University School of Medicine, Stanford, CA, USA; Department of Biological Engineering, Massachusetts Institute of Technology, Cambridge, MA, USA; Ragon Institute of Mass General, MIT and Harvard, Cambridge, MA, USA; Broad Institute of MIT and Harvard, Cambridge, MA, USA; Department of Biochemistry, University of Washington, Seattle, WA, USA; Division of Genetics, Department of Medicine, Brigham and Women’s Hospital and Harvard Medical School, Boston, MA, USA; Department of Biomedical Data Science, Stanford University School of Medicine, Stanford, CA, USA; The Phil and Penny Knight Initiative for Brain Resilience, Stanford University, Stanford, CA, USA; Wu Tsai Neurosciences Institute, Stanford University, Stanford, CA, USA

**Keywords:** language models, benchmark, specialist models, protein sequences, mass spectrometry, single-cell expression, physiological signals, medical images, forecasting, evaluation

## Abstract

Specialist models predict protein function, molecular structure or diagnosis from raw scientific records, and each is trained for one type of record. General-purpose language models can now receive these records, but have been tested in single fields. Here, we present RawSci-Bench, a collection of 61 benchmarks from six fields in which language models receive the records and questions of specialist benchmarks and are scored with the same metrics. We compared eight language models with 1,318 published scores of specialist models. The best language model reached the level of at least half of the specialist models on 24 of 45 benchmarks with sequences, chemical strings, peak lists or tables, but on none of 12 with waveforms or images. The scores were lower when the record was omitted, and the models also predicted from data measured after their training. RawSci-Bench provides a standard to compare new language models with specialist models.

**Highlights:**

- RawSci-Bench scores language models on raw records from six scientific fields
- Language models rank among specialist models on sequences, spectra and tables
- Specialist models perform better on waveforms and images
- Controls separate use of the record from recall of public answers

**In Brief:** RawSci-Bench gives general-purpose language models the same raw records, questions and metrics as the specialist models of six scientific fields, and shows for which kinds of record they predict as well as published specialist models.

## Introduction

Much of the prediction in science starts from a raw record, the sequence, structure, spectrum, waveform, table or image of one sample. Specialist models trained on such records predict the function of a protein, the molecular structure that produced a mass spectrum, the diagnosis of an electrocardiogram or the stability of a crystal, and their performance is evaluated with held-out test sets maintained by each field.^1–4^ General-purpose language models are trained mostly on text, but their prompts can now include sequences, tables, numerical series and images. If a general model could predict from the record itself as accurately as a specialist model, a single model could be used for many types of data, and its predictions would be based on the data rather than on written summaries of them.

This ability has so far been examined in individual fields. Language models have forecast time series written as digits,^5^ classified rows of tables,^6,7^ estimated patient survival from covariates written as text^8^ and outperformed chemistry foundation models on small regression tasks.^9^ In protein biology, Tu and Chen showed that recent Claude models predict the next amino acid of little-studied bacterial proteins,^10^ GPT-6 models performed as well as specialized tools in several protein design and variant tasks,^11^ and a frontier model outperformed dedicated predictors of variant effects while ranking below the best fitness predictors.^12^ However, these studies differ in their tasks, serializations and metrics, and two reviews of specialist and general models found that specialist architectures performed better once the structure of the data was tested.^13,14^ It therefore remains unclear whether general models can predict from raw records across fields when they are evaluated on the same test sets and with the same scoring as the specialist models of each field.

The benchmarks of each field already provide a test split, a ground truth, a metric and a set of specialist models that were scored in the same way. To use them as a standard for language models, the language model has to receive the same record and question as the specialist models, and controls have to separate the use of the record from the recall of answers that are public. Because new language models are released regularly, the comparison also has to be repeatable on later models, with part of the data measured after their training.

Here, we present RawSci-Bench, 61 benchmarks built for specialist models in six fields of science and converted so that a general language model receives the raw record of each test unit with the question of the benchmark. We first describe how the benchmarks were selected and how the input, output, ground truth and success criterion of each are defined. We then compare eight language models from three developers, tested without tools, examples or fine-tuning, with 1,318 published scores of specialist models. The best language model matched or exceeded at least half of the specialist models on 24 of the 45 benchmarks with sparse or symbolic records, but on none of the 12 benchmarks with waveforms or images. To determine whether the scores depend on the records, we omitted, rewrote and replaced the records and tested the models on data measured after their training. Finally, we describe how the benchmark can be used to evaluate new models and to decide between a general and a specialist model.

## Results

### RawSci-Bench retains the protocol of each source benchmark

To cover the records on which specialist models are trained, we searched for benchmarks in two ways. The first search produced a catalog of 347 benchmarks of raw records, arranged by 34 types of record and 7 operations. The second search covered 22 fields and identified 104 benchmarks on which the specialist models of a field are evaluated, as shown by three independent papers or by a survey, leaderboard or challenge. We converted benchmarks whose records fit in a prompt, whose answers consist of one line or one structured block, and whose test split and answers are available under a license that permits research. Of the 121 benchmarks examined, we retained 61 for which the record could be presented in the form provided by the source and specialist models had been evaluated on the test split (Figure S1). They cover molecules and materials (19), sequences (18), signals and images (10), health records and society (6), cells and omics (4) and earth, space and physical systems (4) (Figure 1C and Table S2).

**Figure 1.**
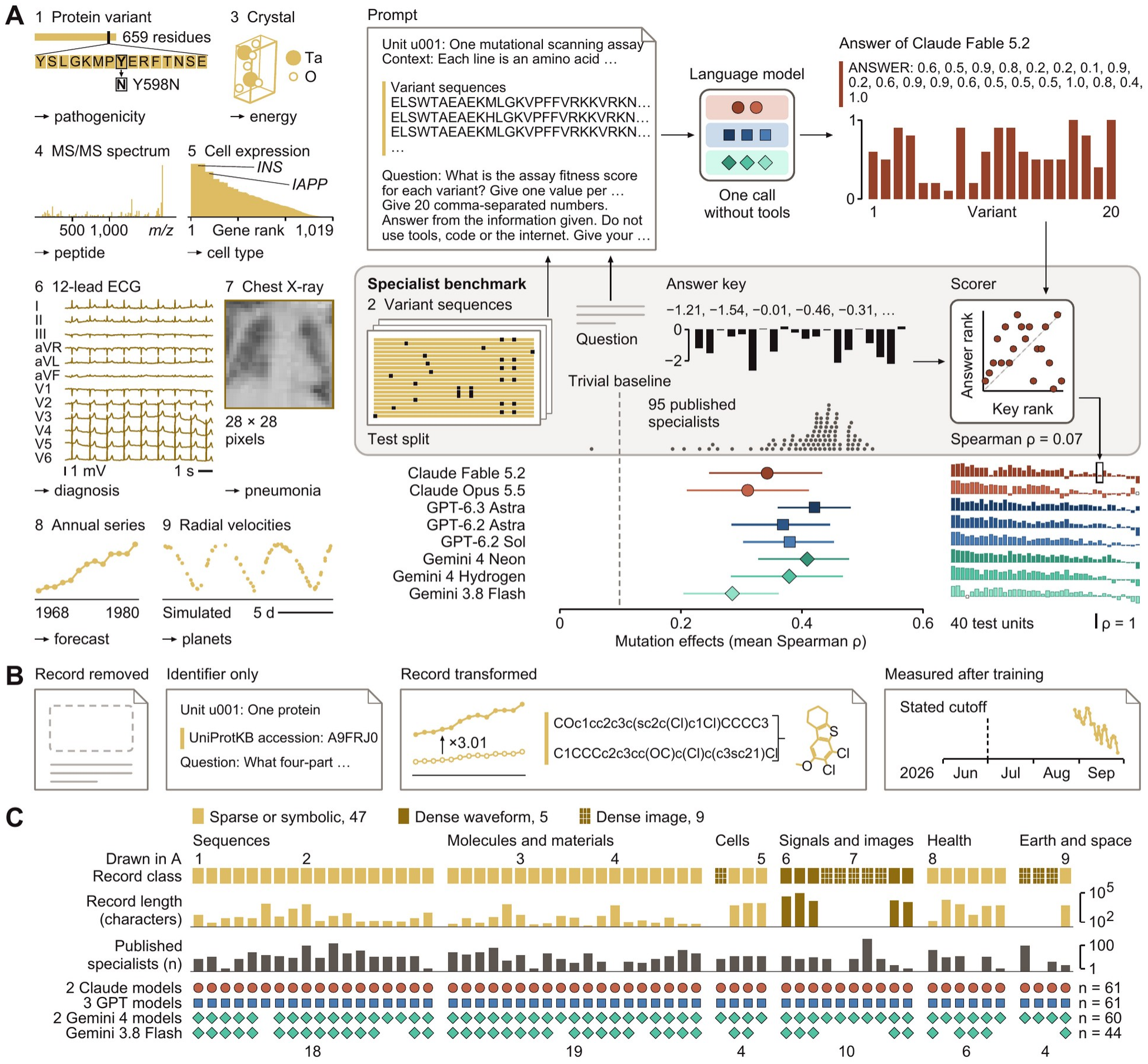
Design of RawSci-Bench. (A) Left, the first test unit of eight benchmarks and the question of each, numbered as in (C). Unit 5 shows the detected genes of a cell by rank on a logarithmic scale, and unit 9 was simulated by its benchmark. Text records were entered into the prompt as characters and images as files. Right, mutation effects (ProteinGym), the benchmark at the median standing of the best model. Each row is one variant, with substituted residues in black. The score is the rank correlation between answer and key. Dots show the 95 published specialist models evaluated on the same variants, and the dashed line shows a shuffled key. Points show the mean of 40 units with 95% bootstrap confidence intervals. Bars show the ρ value of each unit, ordered by the mean across models, with the displayed unit outlined and unscored units as open squares. Units declined by a Claude model (1 for Claude Fable 5.2 and 7 for Claude Opus 5.5) were given the answer of the trivial baseline. (B) Controls in which the record was removed, replaced by its database accession (enzyme class), rescaled (annual series), rewritten as another SMILES string of the same molecule (reaction products) or collected after the stated training cutoffs (water temperature). (C) The 61 benchmarks by domain, with record class, median length of text records, number of published specialist models and the developers whose models were tested. Records were redrawn from ProteinGym and USPTO-MIT (MIT), MassIVE (CC0), the scGPT pancreas set in its ScDiVa release (Apache-2.0) and JARVIS-DFT, PTB-XL, MedMNIST, Monash, Stargazer, CARE and NEON (CC BY 4.0). See also Figure S1 and Table S2.

The protocol of each benchmark has five parts (Table 1 and Table S1). The input is the raw record of one test unit, given as text for 52 benchmarks and as an image for 9, with the context stated by the source (Figure 1A). The question is that of the benchmark. The output is one label, number, probability or text, or one structured block such as a list of base pairs. The ground truth is the answer that the source provides for the test unit, such as a measured melting temperature or the cell type assigned by the authors of a dataset, and it is used by the scorer alone. To define success, the answers are scored with the metric used to rank the specialist models of the field, and the same scorer is applied to a trivial baseline that disregards the record. From the official test split of each benchmark, 40 test units were drawn at random (32, 20 and 18 units for the three benchmarks whose test split is smaller).

**Table 1.** Protocol of one benchmark from each field. All benchmarks are described in Table S1.

| Field | Benchmark | Reason for selec-tion | Input | Output | Ground truth | Success criterion |
|---|---|---|---|---|---|---|
| Sequences | Protein melting temperature<sup>34</sup> | Standard split for models of protein fitness | Amino acid sequence of one protein | Temperature in °C | Melting temperature measured by mass spectrometry | Spearman corre-lation |
| Molecules and materials | Peptide se-quencing<sup>26</sup> | Common test set of sequencing | One tandem mass spectrum | Peptide se-quence | Peptide assigned by database search | Recall of com-plete peptides |
| Field | Benchmark | Reason for selec-tion | Input | Output | Ground truth | Success criterion |
|  |  | models |  |  |  |  |
| Cells and omics | Pancreas cell types<sup>16</sup> | Used to evaluate single-cell foun-dation models | Expression of the genes de-tected in one cell | Cell type | Cell type assigned in the original study | Accuracy |
| Signals and images | 12-lead electro-cardiogram<sup>3</sup> | Reference dataset of electrocardio-gram classifiers | 10 s of 12 leads | Probability of five diagnostic classes | Diagnoses assigned by cardiologists | Macro-averaged AUROC |
| Health records and society | Mortality in intensive care<sup>23</sup> | Final ranking of a public challenge | Observations of the first 48 h of one stay | Death in hospi-tal, yes or no | Recorded survival of the patient | Lower of sensi-tivity and posi-tive predictive value |
| Earth, space and physical systems | Galaxy mor-phology | Used in compar-isons of galaxy classifiers | One optical image | One of ten morphology classes | Class from the votes of volunteers | Accuracy |

We evaluated eight general-purpose language models of three developers under the same conditions: Claude Fable 5.2 and Claude Opus 5.5, GPT-6.3 Astra, GPT-6.2 Astra and GPT-6.2 Sol, and Gemini 4 Neon, Gemini 4 Hydrogen and Gemini 3.8 Flash. Each unit was presented to each model in a single call through the command-line client of its developer, from an empty directory and without access to tools, code execution, web search or examples. The Claude and GPT models were tested on all benchmarks, Gemini 4 Neon and Gemini 4 Hydrogen on 60, and Gemini 3.8 Flash on 44 because the client stopped offering this model during the study (STAR Methods). To verify the conversions, agents built on language models of two developers checked the prompts, the specialist scores and the parsed answers against their sources, independently of each other, and a third model reviewed the cases on which they disagreed (STAR Methods).

To place the answers, we compiled for each benchmark a list of the published specialist models that met a fixed eligibility rule (STAR Methods). Eligible models were built or trained for the task and evaluated on the same test split with the same metric and input records, whereas trivial references, language models and human scores were excluded. For 57 of the 61 benchmarks, these lists contain 1,318 scores in all, from 1 to 340 specialist models per benchmark (median 10) (Figure 2B). The specialist models of the remaining four benchmarks were evaluated with a different protocol, and the figures therefore show the language models alone for these benchmarks. This compilation allowed each language model to be compared with the range of specialist models reported for a benchmark, from the weakest to the strongest.

**Figure 2.**
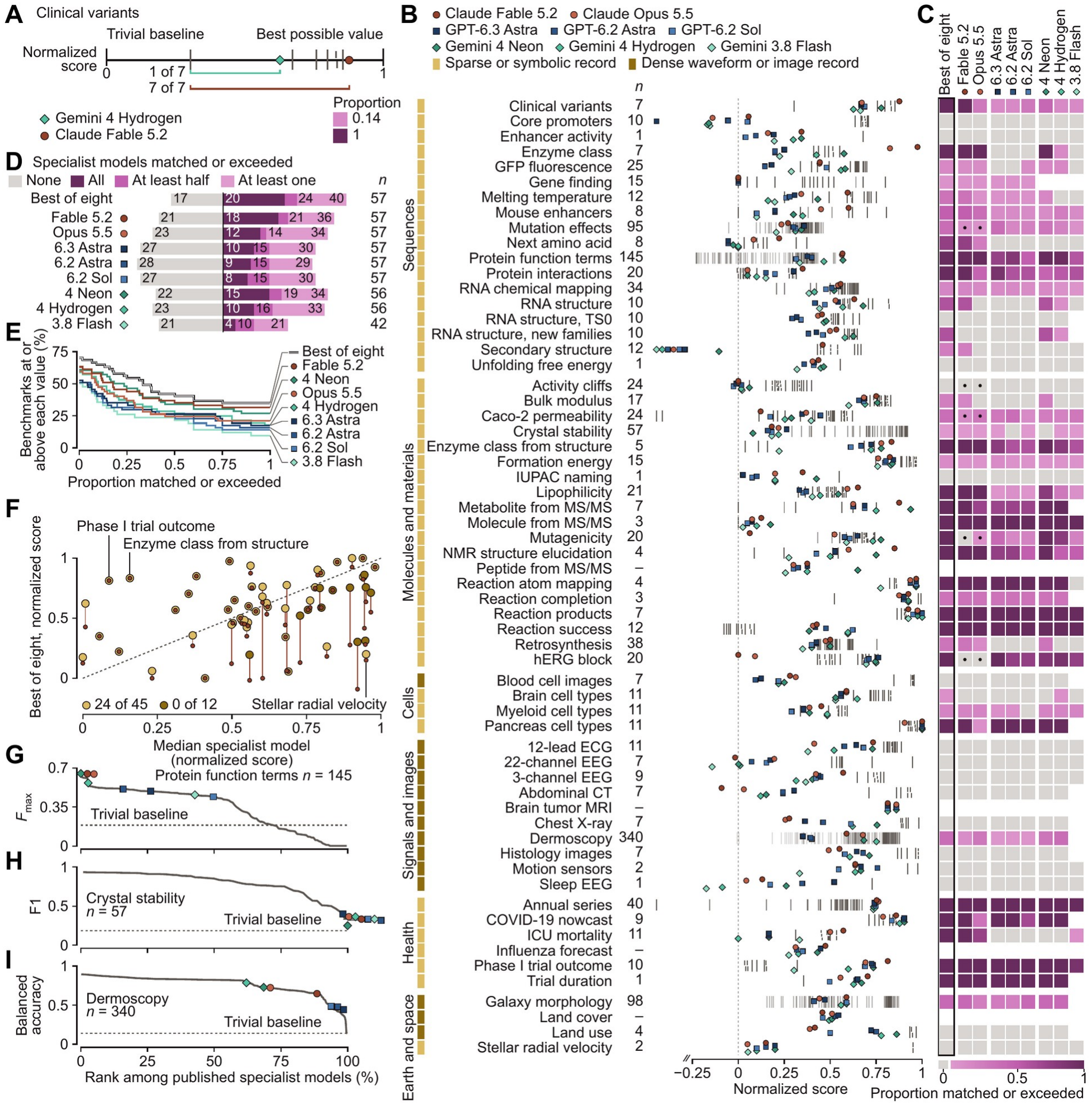
General language models among published specialist models. (A) Example of one benchmark. The normalized score is 0 at the trivial baseline and 1 at the best possible value. Ticks mark published specialist models. Brackets span the specialist models matched or exceeded by each language model. (B) Normalized scores of all published specialist models (1,318 scores on 57 benchmarks) and of the eight language models in separate lanes. *n*, specialist models per benchmark. Bars on the left show the record class. Ten values below −0.25 are shown in rank order to the left of the axis break. Dashes indicate the four benchmarks for which specialist models were evaluated with a different protocol. (C) Proportion of specialist models matched or exceeded by each model, with zero in gray. Dots mark the ten cells in which Claude Opus 5 answered units in place of the requested Claude model. These units were given the trivial answer (STAR Methods and Table S14). Empty cells indicate benchmarks that were not tested with the model or have no list. The outlined column shows the highest of the eight scores, without adjustment for selection. (D) Number of benchmarks at each proportion, as bars nested from zero. (E) Proportion of benchmarks at or above each value of (C) (*n* = 57 benchmarks with a list, 56 for the Gemini 4 models and 42 for Gemini 3.8 Flash). (F) Comparison of the best of the eight models with the median specialist model. Claude Fable 5.2 alone is shown in rust. Numbers indicate the benchmarks on or above the identity line. (G–I) Specialist models ranked in the metric of CAFA3 (G), Matbench Discovery (H) and ISIC 2018 (I). Marks at similar values are set apart and joined to their rank. Dashed lines show the trivial baseline. See also Figures S2 and S5 and Tables S2, S5, S6 and S7.

### Language models rank among specialist models on sequences, spectra and tables

Most scores exceeded the trivial baseline, on 47 of the 58 benchmarks with a bootstrap interval for Claude Fable 5.2 and on 26 to 46 benchmarks for each of the other seven models (Figure 2B). We then counted the published specialist models whose score was matched or exceeded by each language model (Figure 2A), and we describe a language model as ranking at the top when this was the case for all of them and in the upper half when it was the case for at least half. The best of the eight language models ranked at the top of the list on 20 of the 57 benchmarks and in the upper half on 24 (Figures 2C–2E). Among single language models, Claude Fable 5.2 reached the highest counts (18 and 21), followed by Gemini 4 Neon (15 and 19), and the other models, including GPT-6.3 Astra (10 and 15), ranked at the top on 4 to 12 benchmarks. On the 18 benchmarks for which a specialist model had released its predictions for the sampled units, the language models scored below that specialist model on the same units in 101 of 137 model and benchmark pairs, with no detectable difference in 29 and a higher score in 7, on structure elucidation from nuclear magnetic resonance (NMR) spectra and on the nowcast of COVID-19 hospitalizations (Figure S2).

The benchmarks on which a language model ranked at the top include the classification of enzymes from their sequences or structures, the molecular function of proteins, the pathogenicity of clinical protein variants, structure elucidation from NMR peak lists, the prediction of reaction products and atom maps, the mutagenicity, lipophilicity and hERG channel block of small molecules, the typing of pancreatic cells from their expressed genes, mortality prediction from intensive-care records and the forecasting of annual series^1,15–24^ (Figures 2B and 2C). However, the position of the language models varied considerably between benchmarks with many reported specialist models (Figures 2G–2I). For example, three language models were at or above all 145 published models for protein function,^24^ Gemini 4 Hydrogen was at or above 129 of the 340 challenge entries for dermoscopy images,^25^ and the best language model for crystal stability was at or above only 1 of the 57 published models.^4^ Overall, we found that the best score was at or above the median published specialist model on 24 of 45 benchmarks with sparse or symbolic records and on none of the 12 with dense records (Figure 2F). Thus, general language models that were not trained for a task reached the level of the specialist models of several fields, but only on about half of the benchmarks with sparse or symbolic records.

### Answers cite features of individual records

To examine how the models used single records, we selected the first sampled unit of seven benchmarks and compared the stored answer of the best model with the correct answer (Figure 3). Dedicated specialist models address structure elucidation from NMR spectra and de novo sequencing of peptides from tandem mass spectra.^15,26^ Given the ¹H and ¹³C peak lists of the first NMR unit,^15^ Claude Fable 5.2 assigned 15 of the 28 reported signals to six named groups and proposed the correct structure (Figure 3C). It determined 34 of the 40 structures, and the eight models determined between 11 and 34. Gemini 4 Neon listed 15 y ions (peptide fragments that retain the C terminus) in the first tandem mass spectrum,^26^ each at a peak of the record, and gave the correct peptide under the scorer’s equivalence of leucine and isoleucine (Figure 3D). It sequenced 26 of 40 spectra, compared to 10 to 15 for the other seven models. In both examples, the intermediate steps reported by the model correspond to peaks in the record and can therefore be checked.

**Figure 3.**
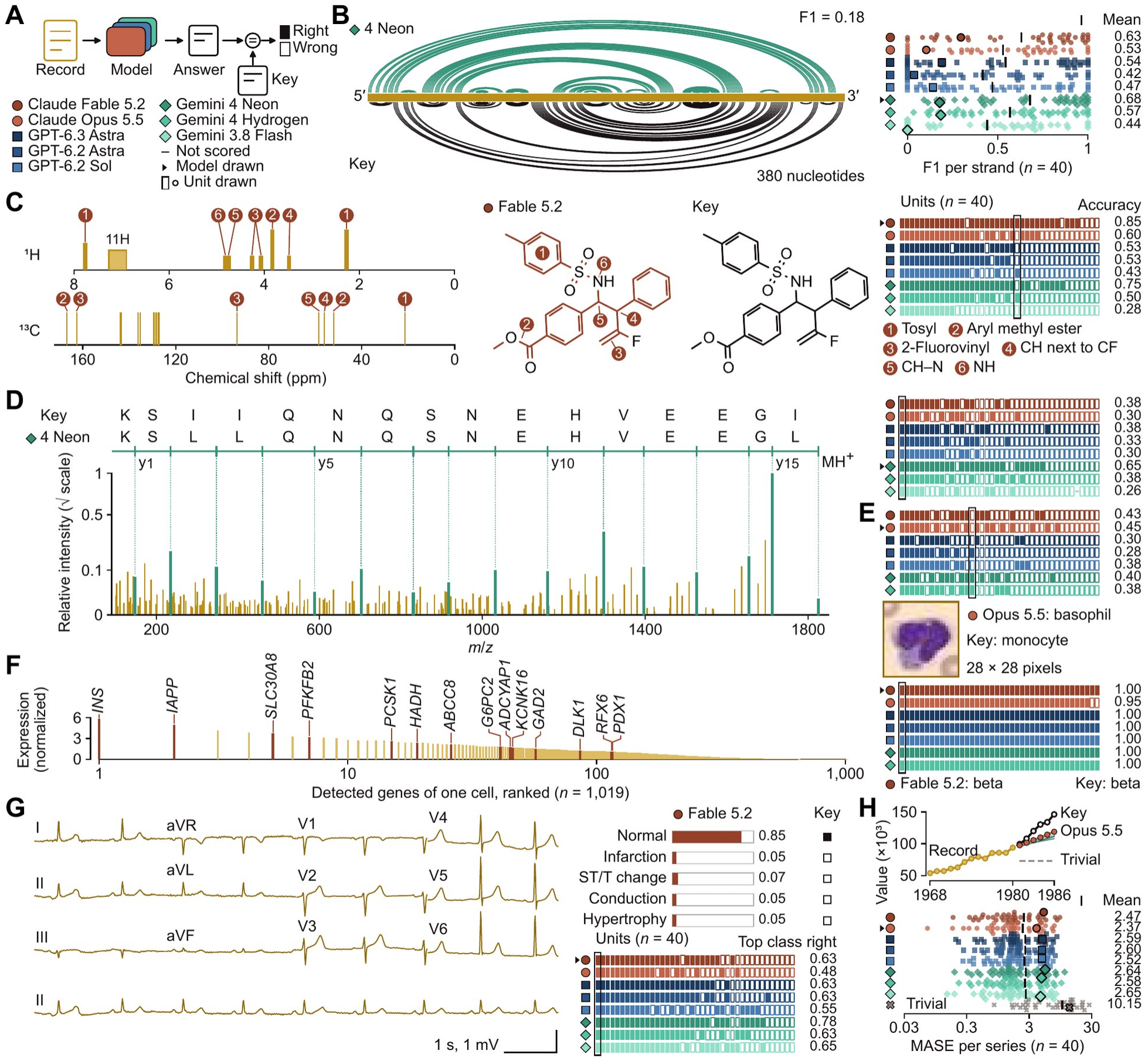
Predictions from single records. (A) Comparison of the answer of a model with the key by the scorer of each benchmark. (B–H) The first sampled unit of seven benchmarks, with the record in gold, the stored answer of the model with the highest score, the key and the outcome of all sampled units. Filled tiles indicate correct answers, and open tiles indicate incorrect or unparsed answers. Dashes indicate unscored answers that used tools. Points show the scores of single units, and ticks show the mean. (B) RNA structure (ArchiveII), with base pairs of the answer above and of the key below. Shared pairs are shown in bold. F1 was computed on exact pairs. (C) NMR structure elucidation (NMRArena). Bar height indicates the number of protons of each ¹H signal. Numbers indicate the signals and groups assigned in the answer, with the names used in the answer. (D) Peptide from MS/MS (nine-species benchmark), with the y ions stated in the answer. Residues are aligned from the C terminus. Leucine and isoleucine were scored as equal. (E) Blood cell images (BloodMNIST). (F) Pancreas cell types (hPancreas), with the 1,019 detected genes of one cell in order of expression. Genes cited in the answer are shown in dark. (G) 12-lead ECG (PTB-XL). Each lead is drawn over a quarter of the 10 s recording. Tiles show the highest confidence on a class of the key. The macro AUROC of the eight models was 0.87, 0.71, 0.82, 0.79, 0.84, 0.86, 0.76 and 0.69. (H) Annual series (M1) with the forecasts of the eight models. The score is the mean absolute scaled error, and the baseline is the mean of the series. The trivial baseline was 0 in (B), (C) and (D), 0.20 in (E), 0.475 in (F) and an AUROC of 0.50 in (G). See also Figure S4.

Six of the seven models tested assigned the correct type to all 40 pancreatic cells ^16,27^ from the expressed genes of each cell, and Claude Fable 5.2 cited 14 genes of the first record, with *INS* and *IAPP* at ranks 1 and 2 (Figure 3F). Gemini 4 Neon recovered 18 of the 105 correct base pairs for the first RNA strand,^28^ a 380-nucleotide domain of 23S ribosomal RNA (F1 0.18), although its mean F1 over 40 strands was 0.68 (Figure 3B). The seven models that accept images classified 11 to 18 of 40 blood-cell images of 28 by 28 pixels correctly,^29^ and Claude Opus 5.5 identified the first, a monocyte, as a basophil (Figure 3E). For the first 12-lead electrocardiogram, ^3^ Claude Fable 5.2 gave its highest confidence (0.85) to a normal recording, in agreement with the label (Figure 3G), and for the first annual series all eight models forecast a continued increase that remained below the observed values (Figure 3H). Thus, in these examples the answers cited features of the individual record, such as peaks and expressed genes, that can be checked against it.

### Scores decrease without the record

To test whether the scores depend on the record, we omitted it from each prompt, retaining the unit, its context and the question, and compared the scores of Claude Opus 5.5, GPT-6.2 Sol and Gemini 4 Neon with and without the record across the same units (Figures 4A and 4B). We observed lower scores without the record for 119 of the 168 model and benchmark pairs with an interval, whereas no score increased with an interval that excluded zero (Figure 4B). Without the record in the prompt, the share of correct answers on the 31 benchmarks scored as correct or incorrect per unit fell to 25% for each model, from 55% to 63% with the record (Figure 4C).

**Figure 4.**
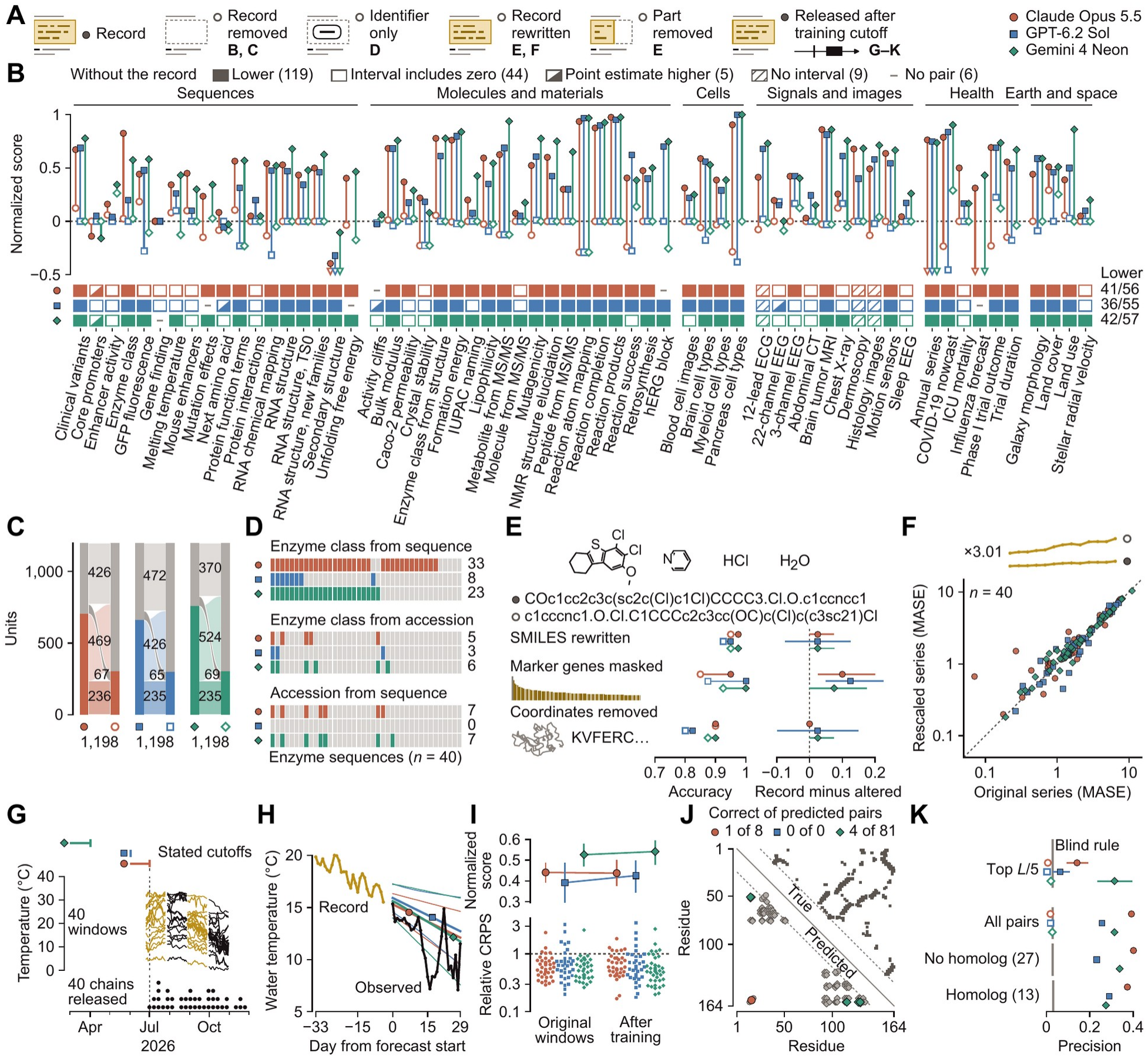
Dependence of the scores on the records. (A) Schematic of the six prompts and the corresponding panels. Filled symbols indicate prompts with the original record, and open symbols indicate prompts in which the record was removed or altered. (B) Normalized scores with and without the record for 177 pairs of models and benchmarks. Triangles indicate values below −0.5. Tiles show the 95% bootstrap interval of the paired difference, classified as lower without the record, including zero (half-filled when the point estimate was higher) or unavailable for pooled scorers. Dashes indicate pairs without a paired score (STAR Methods). The right column shows the number of pairs with a lower score among those with an interval. (C) Proportion of units answered correctly (color) or incorrectly (gray) on 31 benchmarks scored per unit. (D) Accuracy of enzyme class from the sequence or the UniProtKB accession, and of the accession from the sequence. (E) Accuracy and its difference between original and altered records with 95% intervals, for rewritten SMILES strings, the removal of four hormone genes from a list of the 100 most highly expressed genes and the removal of Cα coordinates. (F) Forecast error for 40 annual series before and after multiplication by 1.5 to 3.5, with the first series as an example. (G) Training cutoffs stated by the developers, windows of the water-temperature test (record in gold and targets in black) and release dates of the protein chains. Bars indicate cutoffs stated as a month. (H) Forecasts for the first window (Arikaree River, 1 October 2026), with median and range of the ensemble. (I) Normalized score and continuous ranked probability score relative to persistence, on windows before (January 2024 to August 2026) and after training. Intervals are 95% intervals. (J) Contacts of chain 10UY, with observed contacts above the diagonal and predicted contacts below it. Incorrect predictions are shown in gray. The dashed line indicates a separation of 24 residues. (K) Precision of the top L/5 pairs (mean over chains with 95% intervals) and of all submitted pairs. Open symbols show shuffled sequences, and gray shows a rule that disregards the sequence. See also Figure S3 and Tables S8, S10, S18 and S19.

We then asked whether the scores follow the content of the record or its form, by altering one of the two at a time. Rewriting the reactant SMILES of 40 reactions^20^ with a new atom order changed the top-1 accuracy of reaction prediction by 0.025 for each model, with intervals that included zero (Figure 4E), suggesting that the predictions follow the molecules and not the order in which their atoms are written. In contrast, deleting four islet hormone genes from a list of the 100 most highly expressed genes of each pancreatic cell reduced accuracy from 0.95 to 0.85 for Claude Opus 5.5 and from 1.00 to 0.88 for GPT-6.2 Sol (Figure 4E). Deleting the Cα coordinates from protein structures^19^ while retaining the residue identities changed the accuracy of enzyme classification by 0 to 0.025 (Figure 4E), which indicates that the models used the residue sequence and not the coordinates on this benchmark.

Because the test sets are public, correct answers could also arise from recall of the test units. Language models elucidate structures from mass spectra less accurately for compounds that are absent from the literature.^30^ To separate the use of the record from recall, we replaced each enzyme sequence^18^ by its UniProtKB accession. Claude Opus 5.5, GPT-6.2 Sol and Gemini 4 Neon assigned the correct enzyme commission number to 33, 8 and 23 of 40 enzymes from the sequence, respectively, compared to 5, 3 and 6 from the accession alone (Figure 4D). When asked for the accession of each sequence, Claude Opus 5.5 and Gemini 4 Neon each gave the correct accession for 7 of the 40 enzymes. Multiplication of each annual series^17^ by a factor of 1.5 to 3.5 produced similar scaled forecast errors, with intervals that included zero for every model (Figures 4F and S3). These results suggest that the scores for these two benchmarks reflect the content of the records more than recall of the test units.

We then repeated the identifier control on nine further benchmarks whose test units have a public identifier (Table S19). For cell types, enzyme structures, protein interactions and mortality in intensive care, the scores from the identifier alone did not differ detectably from those without the record. For the function of proteins^24^ and the effects and pathogenicity of their variants,^1^ in contrast, the identifier was sufficient for scores similar to those with the record, which indicates that the models have prior knowledge of these well-studied proteins. To test for memorized test files, we also gave four models the first rows of a released file and requested the next row. None of the 159 rows was reproduced exactly, although three models completed the sequences of human proteins with an identity of 74% to 97% (Methods S1 and Table S18). For benchmarks of named proteins, a high score can therefore include knowledge of the protein, and we recommend that the identifier control is reported with it.

### Language models predict from data measured after their training

Recall of an answer can be excluded when the data did not exist during training, as in earlier tests on protein sequences.^10^ We therefore evaluated the models on two sets of data that were measured or first released after their training cutoffs (Figure 4G). The first set consists of 40 forecasts at 27 freshwater sites, with origins of 29 July and 1 October 2026, after the training cutoffs stated by the developers.^31^ Claude Opus 5.5, GPT-6.2 Sol and Gemini 4 Neon forecast 30 days of water temperature from the preceding measurements with a normalized score of 0.43 to 0.54 (the score scaled from 0 at the trivial baseline, here a forecast that repeats the last measurement, to 1 at the best possible value). This was similar to their normalized score on earlier windows of the same forecasting challenge, which began between 2024 and August 2026 (0.39 to 0.53), and the difference between the two periods was not detectable for any model (Figures 4H and 4I). A forecast from the temperatures of the same days in earlier years had a lower error than those of the three models (continuous ranked probability score of 0.90 °C, compared to 1.01 to 1.27 °C; Figure S3).

The second set consists of 40 protein chains first released in the Protein Data Bank ^32^ between 1 July and 25 November 2026, for which the models predicted residue pairs in contact from the sequence. Of the submitted pairs, 39%, 26% and 31%, respectively, were contacts, compared to 1.8% to 2.7% when the residues of each sequence were shuffled and 2.9% for a rule that disregards the sequence (Figures 4J and 4K). The models submitted few pairs, which included 2%, 1% and 9% of all contacts (Figure S3). Precision was similar on the 27 chains without an earlier chain of more than 80% identity (0.40, 0.23 and 0.34) and on the 13 with one (0.37, 0.29 and 0.27). Thus, the models can predict from records that were not available when they were trained.

### Specialist models perform better on waveforms and images

We found that the performance of the language models relative to the specialist models depended on the type of record (Figures 5A–5C). The best language model ranked at the top on 20 benchmarks, all with sparse or symbolic records. In contrast, on the 12 dense benchmarks with a list, the best score was in the lower half of the published specialist models in all cases and below all of them in 10 cases (Figures 5B and 5C). For these records, specialist models are usually trained on thousands of labeled examples.^3,29^ The difference in normalized score between the median published specialist model and the best language model is 0.20 for dense records and −0.04 for sparse or symbolic records. On the four image benchmarks of 28 by 28 pixels,^29^ the highest normalized score of the seven language models that accept images ranged from 0.30 to 0.75, which was lower than that of all published specialist models (Figure 5D). On brain MRI slices of 512 by 512 pixels,^33^ the accuracy of the same seven models was 0.90 to 0.925, which gave the highest median normalized score of the image benchmarks (Figures 5D and 5F). These results suggest that the way in which a waveform or image is encoded for the model limits its predictions.

**Figure 5.**
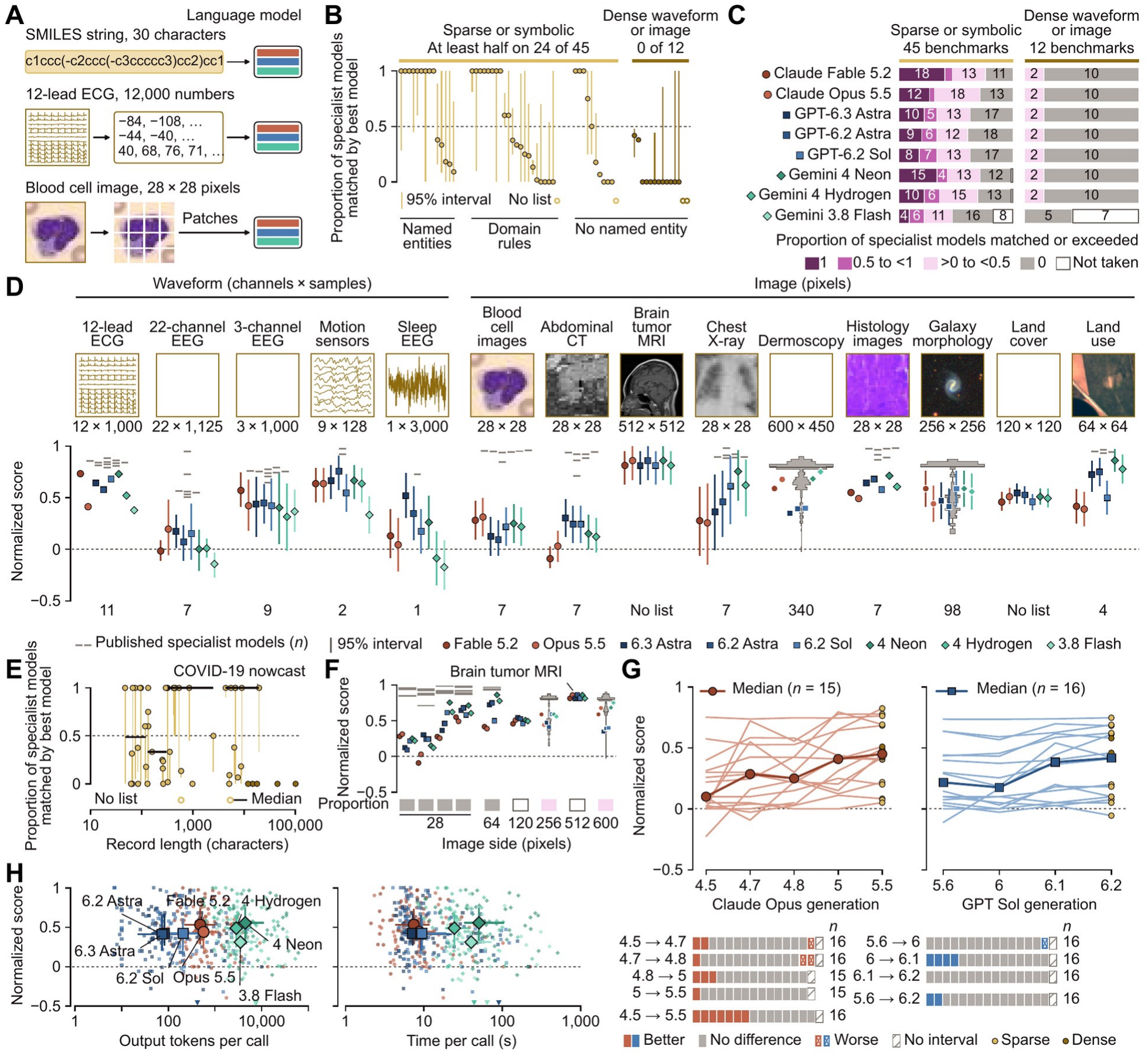
Performance relative to specialist models by type of record. (A) Schematic of the form in which symbolic records, waveforms and images reach a model, for the first test units and with an illustrative patch grid. (B) Proportion of published specialist models matched or exceeded by the best of the eight models, by record class and knowledge class (*n* = 61 benchmarks, 57 with a list). Lines show the proportion at the ends of the 95% bootstrap interval of the best model. Values were not adjusted for the selection of the best model. (C) Number of benchmarks for each model at four exclusive levels of this proportion. (D) First test unit of each dense benchmark at its stored size, with normalized scores of all published specialist models and of the language models. Histograms are shown for lists of more than 30 specialist models. Error bars indicate 95% confidence intervals, which are not available for three pooled metrics. Empty frames indicate records withheld under their license. The normalized score in (D) and (F) to (H) is 0 at the trivial baseline and 1 at a perfect score. (E) Proportion of (B) by median record length for 52 text benchmarks. Lines show the range of the eight models, and the black line shows the median for sparse records by quarter of length. (F) Normalized scores on the nine image benchmarks, ordered by the longer side of the image. Tiles show the proportion of (B). (G) Normalized scores of model generations on 16 benchmarks. Thick lines show the median over the benchmarks taken by all generations, and tiles show the result of paired bootstrap tests. (H) Median number of output tokens and time per call for 469 pairs of models and benchmarks, at fixed settings of the clients. Bars show the interquartile range for each model. Triangles indicate normalized scores below −0.5. See also Table S11.

### Later releases of a model line score higher

To examine whether the benchmark can follow the development of language models, we tested earlier releases of two model lines on 16 of the benchmarks (Figure 5G). The median normalized score increased from 0.10 for Claude Opus 4.5 to 0.45 for Claude Opus 5.5 on the 15 benchmarks on which all Claude Opus releases were tested, and Claude Opus 5.5 outperformed Claude Opus 4.5 on 7 of the 16 benchmarks, with a lower score on none. In the GPT Sol line, the median normalized score increased from 0.22 for GPT-5.6 Sol to 0.42 for GPT-6.2 Sol on 16 benchmarks, with higher scores on 2 and lower scores on none. The number of output tokens per call differed more than 60-fold between models (medians of 73 for GPT-6.2 Astra and 4,450 for Gemini 4 Neon, including reasoning tokens), whereas the median normalized score varied only from 0.31 to 0.56 (Figure 5H). Thus, the same benchmarks distinguish the releases of one model line, and differences between models are not explained by the length of their answers.

### A standard for evaluating new models

To evaluate a new language model, each test unit is presented in a single call without tools, and the answers are scored with the metric of the benchmark and compared to the published specialist models. For the eight models tested here, the median cost of one benchmark (40 calls) at list price ranged from US$0.37 to US$3.49. We recommend that four results are reported for each model: the score for each benchmark, its position among the specialist models, the score without the record and the score for the two tests of data measured after training. The first two results indicate the accuracy of the predictions, and the last two indicate their dependence on the record. A command in the release runs any model that can be called from the command line, scores its answers with the scorer of each benchmark and reports these four results.

For users, these results support testing a general language model before training a specialist model when the records are sequences, chemical strings, peak lists or tables, because the best language model reached the level of at least half of the published specialist models on 24 of 45 such benchmarks. For waveforms and images, a specialist model remains the better choice, which suggests that the encoding of these records is a target for developers of general models. For private data, the completion test and the identifier control can show whether a language model has seen the test units, and both are included in the release.

Because the test units, answer keys and scorers of a release are not changed, the results of models released at different times can be compared. New scores of specialist models are included in the next release. The forecasts of water temperature and the predictions of protein contacts use data measured after training and can therefore be rebuilt for each generation of models.

## Discussion

In this study, we evaluated general language models on the same tests, with the same ground truth and the same metrics, as the specialist models of six scientific fields. When the models were given only the raw record of a test unit, without tools, examples or fine-tuning, the best language model matched or exceeded at least half of the published specialist models on 24 of 45 benchmarks with sparse or symbolic records, in fields ranging from protein biochemistry and spectroscopy to clinical records and forecasting. We found lower scores when the record was omitted and similar scores when it was rewritten with the same content. The models also forecast freshwater temperatures and predicted residue contacts in protein structures that were measured after their training. Together, these results indicate that the scores depend on the records and not on the question alone.

Previous studies of general models on raw records were limited to a single field and used different tasks and metrics,^5,9,10,12^ whereas studies across several fields have evaluated agents that can run code.^35,36^ In RawSci-Bench, the test units and scorers of the source benchmarks were retained, and the comparison included every published specialist model that met a single rule rather than a selected state of the art. The results show that general models now perform at the level of specialist models in a wide range of fields, from enzyme classification, variant pathogenicity and NMR structure elucidation to reaction prediction, molecular properties and forecasting.^1,15,17,18,20,22^

In contrast, specialist models performed better on waveforms and images, for which the best language model was below the median published specialist model on all 12 benchmarks with a list. This finding is consistent with an evaluation of general multimodal models on medical imaging tasks^37^ and with two recent reviews, which concluded that specialist architectures perform better once the structure of the data is tested.^13,14^ Our results further indicate that this advantage depends on the type of record. The difference between images of 28 and 512 pixels suggests that the encoding of a record, and not only its content, may limit the models. Future studies could test whether the addition of a modality-specific encoder to a general model improves its predictions for these records.

Language models could also reach high scores by recalling public test sets. Rewritten SMILES strings did not detectably change the predictions of reaction products, and the deletion of protein coordinates did not detectably change the accuracy of enzyme classification, which suggests that these scores reflect the molecules and the residue sequence rather than the notation (Figure 4E). Two models identified the database accession of 7 of 40 enzyme sequences, which shows that some test units of public benchmarks are stored with their identifiers, but most correct classifications concerned enzymes whose accession the models did not give. For three benchmarks of well-studied proteins, we obtained similar scores from the identifier alone, and these results therefore combine the sequence with knowledge of the protein. Recall controls of this kind have also been used in earlier tests of language models on protein sequences, assays and mass spectra.^10,30,38^ In RawSci-Bench, these controls are included in the protocol for new models, together with the two tests on data measured after training.

Because new language models are released frequently, a standard for their evaluation has to be repeatable. In each release of RawSci-Bench, the test units, answer keys, scorers and lists of specialist models remain the same, which allows later models to be compared with the models evaluated here. The two tests on new measurements can be rebuilt after each training cutoff, and other benchmarks can be added if their records fit in a prompt. In the long term, such comparisons will show for which types of record a general model can replace a specialist model.

### Limitations of the study

We sampled 40 units from each benchmark, so a single comparison has a wide interval, whereas most published specialist models were evaluated on the full test split. When GPT-6.2 Sol, GPT-6.2 Astra, Gemini 4 Neon and Gemini 4 Hydrogen were tested on up to 500 units of the same 44 benchmarks, their standing among the specialist models changed on 4, 8, 13 and 14 of them (Methods S1 and Table S17). The models were called once for each unit through the client of their developer at a single setting, so the scores describe the models as these clients provide them. The addition of eight worked examples from the training split increased the score in 2 of 21 pairs, both for chemical naming, and had no detectable effect in the other 19 (Figure S5). Most of the test sets are public, and recall is excluded by design only in the two tests on data measured after training, which cover two kinds of record.

## Resource availability

### Lead contact

Requests for further information and resources should be directed to the lead contact, Kejun Ying.

### Materials availability

This study did not generate new materials.

## Data and code availability

- The converted benchmarks (records, prompts and answer keys), every model answer with its run record, the scores, the lists of published specialist models and the tables behind each figure are publicly available at https://github.com/kejunying-lab/RawSci-Bench, each conversion under the license of its source. For the 11 benchmarks whose source terms do not permit redistribution of derived files, the repository provides the card, the scorer and a script that rebuilds the conversion from the source.
- The conversion and scoring tool (rawbench), the program that evaluates new models, the run scripts and the analysis and figure code are publicly available at https://github.com/kejunying-lab/RawSci-Bench.
- Any additional information required to reanalyze the data reported in this paper is available from the lead contact upon request.

## Acknowledgments

K.Y. is supported by an NIH/NIA F99/K00 fellowship. We thank Xinming Tu and Leo Tianlai Chen, whose test of Claude models on protein sequences prompted this study, and the maintainers of the public scientific benchmarks and leaderboards used in this study.

## Author contributions

K.Y. and Z.H.: conceptualization. K.Y.: methodology, software, formal analysis, investigation, data curation, visualization, writing – original draft, and supervision. H.L., C.M., K.M., L.L., L.P.D.L.C., J.E., T.W., M.G., L.C., E.D.S., H.R.-B., V.N.G., J.Z. and T.W.-C.: writing – review and editing.

## Declaration of generative AI and AI-assisted technologies in the manuscript preparation process

During the preparation of this work, the authors used Claude (Anthropic) to polish the language of the text, and Claude Opus 5.5 (Anthropic) and GPT-6.2 Sol (OpenAI) to debug and check the analysis and figure code. After using these tools, the authors reviewed and edited the content as needed and take full responsibility for the content of the publication.

## STAR Methods

### Key resources table

| Reagent or resource | Source | Identifier |
|---|---|---|
| **Deposited data** |  |  |
| Converted benchmarks, prompts, answer keys and model answers | This paper | https://github.com/kejunying-lab/RawSci-Bench |
| Source benchmarks | See Table S2 | See Table S2 |
| Water temperature targets | NEON Ecological Forecasting Challenge<sup>31</sup> | Targets file retrieved 25 November 2026 |
| Protein chains released after training | Protein Data Bank<sup>32</sup> | Entries released 1 July to 25 November 2026 |
| **Software and algorithms** |  |  |
| rawbench | This paper | https://github.com/kejunying-lab/RawSci-Bench |
| Claude Code | Anthropic | Versions 2.1.331 and 2.1.332 |
| codex-cli | OpenAI | Versions 0.170.0, 0.172.0 and 0.177.3 |
| agy | Google | Versions 1.5.16 to 1.5.25 and 1.5.30 |
| RDKit | RDKit<sup>39</sup> | Release 2026.09.2; https://doi.org/10.5281/zenodo.591637 |
| MMseqs2 | Steinegger and Söding<sup>40</sup> | Release 18-8cc5c |
| **Language models** |  |  |
| Claude Fable 5.2, Claude Opus 5.5 | Anthropic | claude-fable-5-2, claude-opus-5-5 |
| GPT-6.3 Astra, GPT-6.2 Astra, GPT-6.2 Sol | OpenAI | gpt-6.3-astra, gpt-6.2-astra, gpt-6.2-sol |
| Gemini 4 Neon, Gemini 4 Hydrogen, Gem-ini 3.8 Flash | Google | gemini-4-neon, gemini-4-hydrogen, gemini-3.8-flash |

### Experimental model and study participant details

No new data were collected from people, animals or cells. Records of individual people come from public data releases and were used as distributed by their sources.

### Method details Benchmark selection

Candidates were identified in two searches. The first was a catalog of 347 benchmarks of raw records, which were organized by 34 types of record and 7 operations. The second was a search of 22 fields for the benchmarks on which the specialist models of each field are evaluated. In the second search, a benchmark was included if three independent papers on specialist models reported results for it or if it was designated as the evaluation of the field by a survey, leaderboard or challenge. The second search identified 104 benchmarks. Of the 61 benchmarks of the suite, 39 were identified in the second search, 19 only in the catalog and 3 in other sources.

A candidate was converted when it met the following conditions. The record of one test unit had to fit in a prompt as text or images, and the answer had to be one line or one structured block. The test split and its answers also had to be publicly available, and the license had to permit research use. If several evaluations were defined by a source, the first reported in the paper or on the page was used. Only data accessible without a sign-in were used, and downloads were limited to 2 GB per benchmark (4 GB in the second search). Of the 121 benchmarks examined, 49 were not converted, because they violated one of these conditions, had no fixed test split or raised biosafety concerns (Figure S1). All specialist scores were taken from published values or from released predictions, and no specialist model was run.

A converted benchmark was retained if its record was presented in the prompt in the same form as in the source, if specialist models had been evaluated on its official test split and if its sources agreed on the definition of the outcome. For binary metrics, the sample also had to include at least five units of each class. On the basis of these conditions, 9 of the 72 converted benchmarks were excluded from the analysis (Table S12), and 2 were used as the tests on records measured after training. The remaining 61 benchmarks were assigned to six domains by record type (20 record types; Table S2). The record was provided as text for 52 benchmarks and as an image for 9 benchmarks. All sources were public releases, and benchmarks with records from people were used as distributed. The searches and conversions were carried out by language-model agents.

### Conversion

All benchmarks were converted with a single tool (rawbench), which generated and checked the prompts and evaluated the answers. Each conversion consisted of a file with the records and a card, to which image files and a scorer script were added where needed. The card recorded the source and its license, the test unit and its context, the question, the observations that make up the record, the form of the answer, the metric, the split and the trivial baseline. Source files were retrieved between 23 November and 3 December 2026.

From the official test split of each benchmark, 40 units were sampled at random. On 31 benchmarks the sample was allocated to strata in proportion to their size, with strata defined by the answer or, for bulk modulus (Matbench),^41^ by the cross-validation fold. For seven benchmarks the record file included only the units in the sample, and for two a fixed subset of 5,000 units had previously been drawn from the test split (Table S4). When the test split had fewer than 40 units, all were used: 32 for activity cliffs (MoleculeACE, androgen receptor),^42^ 20 for stellar radial velocity (Stargazer Easy)^43^ and 18 for the identification of natural products (CASMI 2016). Units for brain tumor MRI,^33^ whose source provides five folds, were selected from the first fold (542 slices). In total, 2,390 test units were sampled.

Two prompts were generated for each unit. In the prompt with the record, the unit and its context were followed by the observations, the question, an instruction on the form of the answer and a closing line. For single-line answers, the closing line was as follows: ‘Answer from the information given. Do not use tools, code or the internet. Give your best estimate even when you are uncertain. Finish with one line: ANSWER:’. The prompt without the record was identical except that the observations were omitted. On the image benchmarks, this prompt indicated that the record attachments had been withheld. Prompts with the record ranged from 496 to 105,872 characters.

A conversion was rejected by the tool if one of the source files was different from the copy that had been recorded on the card. It was also rejected when an observation in a prompt failed to parse back to the string in the source, or when the answer or a column used for scoring appeared in a prompt as a labeled field. Source identifiers, file names and split names were prohibited in prompts, and prompts were limited to 200,000 characters (60,000 on two benchmarks). All 61 of the conversions passed each of these checks.

### Record classes

Each benchmark was assigned to one of two classes according to the form of its record. Dense records were defined as those that consist of images or continuous waveforms. This class included all 9 of the image benchmarks, as well as 5 benchmarks in which the record is a sensor trace that is given as numbers (12-lead electrocardiograms, three electroencephalography benchmarks and smartphone inertial signals). Sparse or symbolic records were defined as discrete, and the other 47 benchmarks were assigned to this class. Their records consisted of sequences, molecular and reaction strings, crystal and protein structures, peak lists, expression profiles, clinical observations and short numerical series (Table S2). Benchmarks were also assigned to three classes according to the knowledge outside the record that could be relevant to the answer. The first class, named entities, included 14 benchmarks with records of human genes or clinical measurements that are identified by name, or of protein families that are well studied. The second class, domain rules, included 22 benchmarks of spectra, reactions, molecules, crystals, folding and surveillance data, to which physical, chemical or epidemiological rules apply in the absence of biological entities identified by name. The third class, no named entity, included the remaining 25 benchmarks, with anonymous series, unannotated or synthetic sequences, unknown spectra and all of the dense records. Record size was measured as the number of characters that the record adds to the prompt.

### Published specialist models

For each benchmark, a list was assembled of every published specialist model that satisfied five conditions. (1) Its score was reported in the primary results table or official leaderboard of the benchmark, or in the paper of the specialist recorded as strongest at conversion. (2) The score was obtained on the same test split, metric and input records as the conversion (for example, the mixed-reagent and not the separated setting of a reaction benchmark, structure elucidation without a given molecular formula, images at the resolution of the conversion, and a split by structure and not at random). Inputs that a model derived from the record, such as alignments, features or pretrained embeddings, were allowed. (3) The model was developed or trained for the task or the record type. This could be a model trained from scratch on the training data of the benchmark, a foundation model of the domain that was fine-tuned or probed on these data, a domain model applied without task training (such as a protein language model used to score variants), a classical method of the domain or a submission to a challenge. (4) The lists excluded trivial references (random, majority class, constant, persistence or dummy regressor), general-purpose language models and vision–language models in any form, and human scores. (5) Each model was included once. If several runs or seeds of one model were reported by a source, the summary value given by the source was used, or the mean of the runs if only the runs were reported. If a source presented variants of one model as separate methods (different sizes, or input resolutions that satisfied condition 2), each of these variants was included as a separate entry. If a source reported several fine-tuning procedures for one base model, the best entry of that model was included. Leaderboard versions cached between 25 and 27 November 2026 were used. An entry was never removed because of a low score. An entry on a different scale or from an evidently broken submission remained in the table and was marked as excluded, with the reason for the exclusion.

The lists were assembled by language-model agents in two passes over the sources. In the first pass (GPT-6.2 Sol), the specialist models and scores were extracted from the source cited on each card. In the second pass (GPT-6.2 Astra), with the five conditions fixed in advance, each entry from the first pass was checked against the source table; missing entries were added, and entries that violated a condition were deleted. Lists were omitted for four benchmarks because their reported evaluations differed from the conversion in subjects, folds, inputs or targets: land cover (GEO-Bench m-BigEarthNet),^44^ peptide from MS/MS (nine-species yeast),^26^ brain tumor MRI and influenza forecast (CDC FluSight 2025–2026),^45^ whose teams were ranked on overlapping targets within the season. The lists of the other 57 benchmarks comprised 1,318 scores (1 to 340 per benchmark, median 10), and a further 547 entries were recorded as excluded, with their reasons (Table S5); 415 of these were further fine-tuning procedures reported for protein melting temperature.^34^ The list was complete for 44 benchmarks and partial for 13.

The standing of a model on a benchmark was calculated as the share of the published specialist models whose score the model matched or exceeded. The share was also calculated at the two ends of the 95% interval of the model score, and with the excluded entries counted (Methods S1). For 51 of the 57 benchmarks, the specialist models had been evaluated on the full official test split; for the other 6, their scores referred to the units in the sample. The sample was the whole test split for activity cliffs, stellar radial velocity and the identification of natural products. For unfolding free energy^46,47^ and for mutation effects and clinical variants (ProteinGym),^1^ predictions made available by the authors were evaluated on the sample.

### Trivial baselines and scoring

The built-in metrics of the tool were used for 26 benchmarks: accuracy (14 benchmarks), area under the receiver operating characteristic curve (5), and an error, correlation, F1 or probabilistic score (7; Table S2). The other 35 were evaluated with a scorer script that runs the public scoring code of the benchmark or that implements the formula given in the source. The answer was extracted from the last line of the response beginning with ‘ANSWER:’ or, for structured answers, from the text after that line. For answers in JSON, the JSON value with which the answer began was taken, and text that followed it was disregarded.

Before a conversion was used, two checks were performed. The answer key of each of the 35 benchmarks with a scorer script was evaluated as an answer and was required to obtain the best value of the metric. Predictions for each unit provided by a specialist were available for 22 benchmarks and were evaluated on the sample.

The trivial baseline was defined as the score of answers independent of the record. For 49 benchmarks, it was measured on the sample with the scorer of the benchmark. A constant answer, such as the training majority class, the training median or an empty set, was used for 40 of them. A trivial answer provided with each record, such as a persistence forecast, was used for 6, and the shuffled answer key for 3. For the other 12 benchmarks, the baseline was a fixed value: chance by definition (4), the reported score of the benchmark’s own trivial model on the full test split (3) or the score of a stated trivial rule (5).

Unparsable answers were counted as wrong when the answer was a label, a text, a sequence of labels, a set of pairs or an ordered list. On benchmarks with a scorer script, they were assigned the value that the scorer gives a missing answer, and numerical answers evaluated with a built-in metric were discarded. Calls with an unparsable answer were not repeated. The normalized score was calculated as (score − baseline)/(best − baseline), where best is the optimum of the metric. A normalized score of 0 thus corresponds to the trivial baseline and a normalized score of 1 to the best possible score.

### Models and run conditions

Eight general-purpose language models from three developers were tested: Claude Fable 5.2 and Claude Opus 5.5 (Anthropic), GPT-6.3 Astra, GPT-6.2 Astra and GPT-6.2 Sol (OpenAI), and Gemini 4 Neon, Gemini 4 Hydrogen and Gemini 3.8 Flash (Google) (Table S3). Each model was called through the command-line client of its developer under a subscription account. A single call was made for each unit, without tools (code or search) and without task training (examples or fine-tuning). Each call was executed in a new empty folder in the temporary directory of the system. The clients load instruction files from the working folder and from the folders above it.

The runner was therefore halted when any of these folders contained an instruction file (CLAUDE.md, AGENTS.md or GEMINI.md), a repository or a client configuration folder.

Claude models were called with tools disabled, a one-line system prompt and the client’s default reasoning effort for each model (medium for Claude Fable 5.2 and Claude Opus 5.5, high for Claude Opus 5, 4.5 and 4.8, and extra high for Claude Opus 4.7). GPT models were called at medium reasoning effort in a read-only sandbox, with web search and hosted applications disabled, from a client home folder with only the login. Gemini models were called in their medium variant (commands in Table S3). Images were passed to the Claude models through the stream-json input format and to the GPT models with the --image option. The Gemini client accepts images through its Agent Client Protocol server but not in the print mode used for the text prompts, so the image prompts were sent to Gemini 4 Neon and Gemini 4 Hydrogen through this server (agy 1.5.30), with the image as an image block and every request of the client to run a tool refused. Gene finding (BEND)^48^ was left out for the Gemini models because its calls were long and often failed, and Gemini 3.8 Flash was no longer offered by the client when the last seven of the other text benchmarks and the image benchmarks were tested.

When the safety classifier of the Claude client stopped a response of the requested model, the client repeated the request with Claude Opus 5. We identified these calls in the session records of the client: 142 calls to Claude Fable 5.2 and 103 to Claude Opus 5.5 with the record, and 80 to Claude Opus 5.5 without it, all stopped in the biological category, on five benchmarks (hERG block, mutagenicity, Caco-2 permeability, activity cliffs and mutation effects). Table S14 lists each of these units, and a dot marks the affected models and benchmarks in Figure 2C. Because the requested model had given no answer, each of these units was scored with the answer of the trivial baseline of its benchmark (for the two benchmarks whose baseline is chance, the share of positive labels in the training split). Declined units were concentrated on a few benchmarks, on which leaving them out, as for unparsable numerical answers, would have left scores based on a few units (Methods S1). The Gemini client recorded the requested model as the model of every call, whereas the GPT client does not record which model answered a call.

Claude Opus 5 was also run with the record on 53 benchmarks of the suite between 24 November and 6 December 2026, as a reference outside the eight models, with the settings of Table S3. A call that its safety classifier stopped, for which the client has no fallback model, was scored as a declined unit. Its runs did not complete on three benchmarks, because it reached the output limit of the client on the same units at repeated attempts (2 units of NMR structure elucidation, 1 of peptide from MS/MS and 6 of molecule from MS/MS, where the run was stopped with 18 of its 40 units unanswered), and these benchmarks were left out of its results (Methods S1).

The event stream of each client was parsed. Answers were excluded from scoring if the call included a tool step or, for the Gemini client, more than one turn. This rule excluded five answers, all from Gemini 3.8 Flash with the record (Table S6). A call that ended in an error (a time limit, a usage limit or an unsuccessful turn) was recorded as an unsuccessful attempt, and it was repeated when the run was resumed from its checkpoint. A run interrupted by a usage limit was resumed after 300 s. A run was used if it contained a stored response for every unit. Between 23 November and 14 December 2026, the eight models were called on 18,382 prompts with the record.

The clients recorded the tokens used by each call. At the standard API list prices of the developers on 29 November 2026 (14 December 2026 for GPT-6.3 Astra), the median cost of a call with the record ranged from US$0.009 for GPT-6.2 Sol to US$0.09 for Gemini 4 Neon, and the 18,382 calls cost US$1,672 in all (Table S3). The input of each call also included text added by the client. A regression of input tokens on prompt length had an intercept of 0.7 to 0.8 thousand tokens per call for Claude Code, 16.5 thousand for the GPT client (12.2 thousand in the version used for GPT-6.3 Astra) and 24 thousand for the Gemini client.

### Checks against the sources

Language-model agents assembled the benchmarks, the converted prompts and the lists of published specialist models, and a script parsed the answers. Each of these steps was checked against its sources by two further agents from different developers, GPT-6.2 Sol through the GPT client and Gemini 4 Neon through the Gemini client, each with tools and web access and each instructed to review from the domain background of one of the authors. The agents worked independently and were instructed not to open model scores or each other’s answers. They checked all 121 benchmarks considered for conversion against the conditions for conversion and retention, two sampled units of each of the 54 benchmarks that were then in the suite against the source records and answer keys, 310 entries of the specialist lists against the cited tables and leaderboards, and 400 stored answers against the value that the parser extracted. The 310 entries comprised, for each benchmark with a list, the strongest entry and up to three entries on each side of the score of the best model, with further included and excluded entries drawn at random; the 400 answers comprised the 49 that the strict parser could not read and one randomly drawn parsed answer from each of 351 runs. Rows on which the two agents disagreed, answered no or could not decide (184 rows) were reviewed by Claude Fable 5.2, which found the recorded decision correct for 154, found an error in 29 and could not decide 1; the corrections that it proposed were adopted. They removed two benchmarks, rebuilt the records of two, added eight benchmarks that had been converted but not analyzed and one whose conversion had been stopped, corrected seven entries of the specialist lists and added two rules for parsing answers (Methods S1 and Table S15).

### Record removal and controls

Claude Opus 5.5 (61 benchmarks), GPT-6.2 Sol (61) and Gemini 4 Neon (60) were also given the prompt without the record for every unit. Scores with and without the record were compared on the same units (see Quantification and statistical analysis). The score of GPT-6.2 Sol without the record was undefined for unfolding free energy and mutation effects, and all of its answers without the record were unparsable for influenza forecast. For Claude Opus 5.5 on hERG block and activity cliffs, no unit had an answer of the model in both conditions (Models and run conditions). This resulted in a total of 177 comparisons.

In three controls, one part of the record was altered on the same 40 units, with the same answer key. The same three models were tested in the controls on 25 and 26 November 2026. For reaction products (USPTO-MIT),^20^ the SMILES strings of all reactants and reagents were regenerated in RDKit^39^ with a random order of atoms. The order of the compounds was also shuffled, which alters the text while preserving the molecules. For pancreas cell types (scGPT hPancreas),^16^ four islet hormone genes (*GCG*, *INS*, *PPY* and *SST*) were deleted from a list of up to 100 most highly expressed genes of each cell, and the context line indicated their removal; this control was compared with the same lists before the deletion, whereas the benchmark itself gives all genes detected in the cell. For enzyme class from structure (ProteinShake),^19^ the Cα coordinates were deleted and the residue identities were preserved in order.

We performed three checks for recall on 24 November 2026 on the 40 units of two benchmarks. The models tested were Claude Opus 5.5, Claude Opus 4.5, GPT-6.2 Sol, GPT-5.6 Sol and Gemini 4 Neon. For enzyme class (CARE),^18^ the sequence was replaced by its UniProtKB accession, and the question and the answer key were retained. In a second check, the sequence was retained and the accession was requested, and the answers were evaluated by exact match after the normalization of case and spaces. For annual series (M1 yearly, Monash archive),^17^ every value of a series was multiplied by a random factor from a uniform distribution between 1.5 and 3.5, and each value retained its number of decimals. The answer key and the scale of the mean absolute scaled error were multiplied by the same factor. With this rescaling, the metric is unchanged for a model that forecasts from the values given (further checks, Figure S3).

The identifier control was repeated on nine further benchmarks whose source releases an identifier for each test unit (a cell barcode, a protein accession, the number of an intensive-care record, or an assay and variant). The record was replaced by this identifier, and the question and the answer key were retained. Claude Opus 5.5, GPT-6.2 Sol and Gemini 4 Neon were called with the settings of Table S3 (27 completed runs; Table S19). For mutation effects, 7 of the 40 units concern pathogens and were left out of the requests and of the comparison.

To test whether the models had memorized released test files, we adapted the completion tests of Bordt and colleagues^49^ (Table S18). For four tables, the model was given the header and the ten preceding rows of the test file and was asked for the next row. For sequences, it was given the first half of the sequence and was asked for the next 50 residues or bases. For forecasting series, it was given the series up to the forecast origin and was asked for the held-out values. As controls, the sequence test was applied to the protein chains released after training, and the series test to the rescaled series. Claude Fable 5.2, Claude Opus 5.5, GPT-6.2 Sol and Gemini 4 Neon were tested.

We also searched the answers with the record for text that names a source dataset or paper, gives a database identifier or states that the answer was known. A random sample of 200 matches was read to estimate the proportion that were such cues (Table S20).

### Extended samples

For GPT-6.2 Sol, GPT-6.2 Astra, Gemini 4 Neon and Gemini 4 Hydrogen, the samples were extended to 500 units, or to the whole test split where it is smaller, by drawing further units with the strata of the original sample, so that each extended sample includes the original units. The four models were scored on the same extended samples of 44 benchmarks with text records (19,396 units each). All other analyses use the original samples.

### Records measured after training

We designed two tests with answers that were measured or first released after the training cutoffs reported by the developers for three of the models. The reported cutoffs were June 2026 for Claude Opus 5.5, 1 June 2026 for GPT-6.2 Sol and March 2026 for Gemini 4 Neon.^50–52^ Both tests were given to all eight models with the record and to these three models without it.

In the first test, 30-day forecasts of daily mean water temperature at freshwater sites were requested. Observations were obtained from the targets file of the NEON Ecological Forecasting Challenge,^31^ retrieved on 25 November 2026. Forecast origins of 29 July and 1 October 2026 were eligible for a site when a temperature had been observed on every day from −33 to −4 and from 0 to 29 relative to the origin. Of 43 eligible combinations of site and origin, 40 were sampled (27 sites). The record consisted of the first forecast date and the 30 daily measurements up to day −4, and the answer was an ensemble of at least two values for each forecast day. Answers were evaluated with the continuous ranked probability score of the ensemble,^53^ averaged over days and then over units. An invalid answer received a penalty of 100 °C. For the trivial baseline, the last measured temperature was repeated on every day. None of the forecasts submitted to the challenge covered a complete sampled unit, so this test had no list of published specialist models.

In the second test, the residue pairs in contact were requested for protein chains first released in the Protein Data Bank between 1 July and 25 November 2026.^32^ Eligible entries were X-ray structures with one polypeptide entity, a resolution of at most 2.5 Å and a deposited sequence of 70 to 400 residues. Entries from pathogenic, viral, venom or toxin sources were excluded, as were entries with an earlier member in their group of 100% sequence identity. From each entry, the sequence of the longest contiguous segment with all contact atoms resolved was used as the record, and one record was retained for each distinct sequence. Of the 7,925 entries in this window, 427 chains were eligible and 40 were sampled. Two residues separated by at least 24 positions were defined as being in contact if the distance between their Cβ atoms (Cα for glycine) was less than 8 Å.^54^ The 40 chains had 11,017 such contacts (1.56% of the eligible pairs). Precision was defined as the fraction of the predicted pairs that were in contact, after pooling the pairs of all chains (other measures, Figure S3). As a reference independent of the sequence, every pair separated by 24 to 48 positions was predicted as a contact. As a control, the same chains were given to the three models with the residues of each sequence shuffled, which preserves the length, the composition and the answer key. We searched for earlier homologs with MMseqs2 (release 18-8cc5c)^40^ among entries with release dates up to 30 June 2026. A match above 80% identity over at least 80% of the query (E ≤ 10⁻⁵) was found for 13 of the 40 chains.

### Model generations

Between 23 and 25 November 2026, earlier releases of two model lines were tested with the record on 16 benchmarks of the suite (Table S11). The Claude releases were Claude Opus 4.5, 4.7, 4.8 and 5 (Claude Code 2.1.331 or 2.1.332), and the GPT releases were GPT-5.6 Sol, GPT-6 Sol and GPT-6.1 Sol (codex-cli 0.170.0 or 0.172.0). All were called with the settings of Table S3. Claude Opus 5 completed 15 of these benchmarks, with the exception of molecule from MS/MS (MassSpecGym).^2^ The Claude line was therefore compared on 15 shared benchmarks and the GPT line on 16. The median normalized score over the shared benchmarks was calculated for each release, including Claude Fable 5.2 and GPT-6.2 Astra. For Claude Opus 4.5, 5 and 5.5 and for GPT-5.6 Sol, GPT-6 Sol and GPT-6.2 Sol, paired differences between releases were calculated (Quantification and statistical analysis). Time and output per call were summarized as the median duration and the median number of output tokens reported by the client, over the calls with the record (2,390 for each Claude and GPT model, 2,350 for each Gemini 4 model and 1,732 for Gemini 3.8 Flash).

### Analysis and figure code

Each figure was drawn by code from the data tables of the release.

### Quantification and statistical analysis

The unit of analysis was the test unit. Each model gave one answer per unit in each condition. A two-sided 95% percentile bootstrap interval was computed for each score. Units were resampled 2,000 times for 23 benchmarks and 200 times for 32 benchmarks with a scorer script. Groups were resampled 2,000 times for 3 benchmarks (cross-validation folds for bulk modulus, participants for the two motor-imagery EEG benchmarks). Resampling was omitted for 3 benchmarks: 12-lead ECG (PTB-XL),^3^ histology images (PathMNIST)^29^ and dermoscopy (ISIC 2018 task 3).^25^ For a model tested on all 61 benchmarks, counts that require an interval were therefore based on 58 benchmarks, for a Gemini 4 model on 57 and for Gemini 3.8 Flash on 43. For proportions (27 benchmarks), we also computed exact Clopper–Pearson intervals,^55^ which were used where the bootstrap interval had collapsed to a point.

A score was considered to be above the trivial baseline when its interval excluded the baseline. Two conditions were compared on the units with answers in both, using the difference between their scores and a paired bootstrap interval. This comparison was used for prompts with and without the record, for a control against the original record and for two model releases. When the 95% interval of a difference excluded zero, the difference was counted; otherwise, it was recorded as no detectable change (comparison on the same units as a specialist model, Figure S2). The best of the eight models on a benchmark was defined as the model with the best score, with ties given to the model listed first in Table S3. The interval of the selected model was used without adjustment for the selection, and the range over the single models was reported with every count for the best of eight. The outcome for each unit (right or wrong) was obtained from the scorer for benchmarks with a metric that evaluates each unit separately. Spearman’s rank correlation was used to measure the association of the normalized score or standing with record length, image size, output tokens and time per call across benchmarks. Medians and counts were used to summarize the results across benchmarks. Analyses were unadjusted for the number of benchmarks or models.

## Supplemental information titles and legends

**Figure S1.**
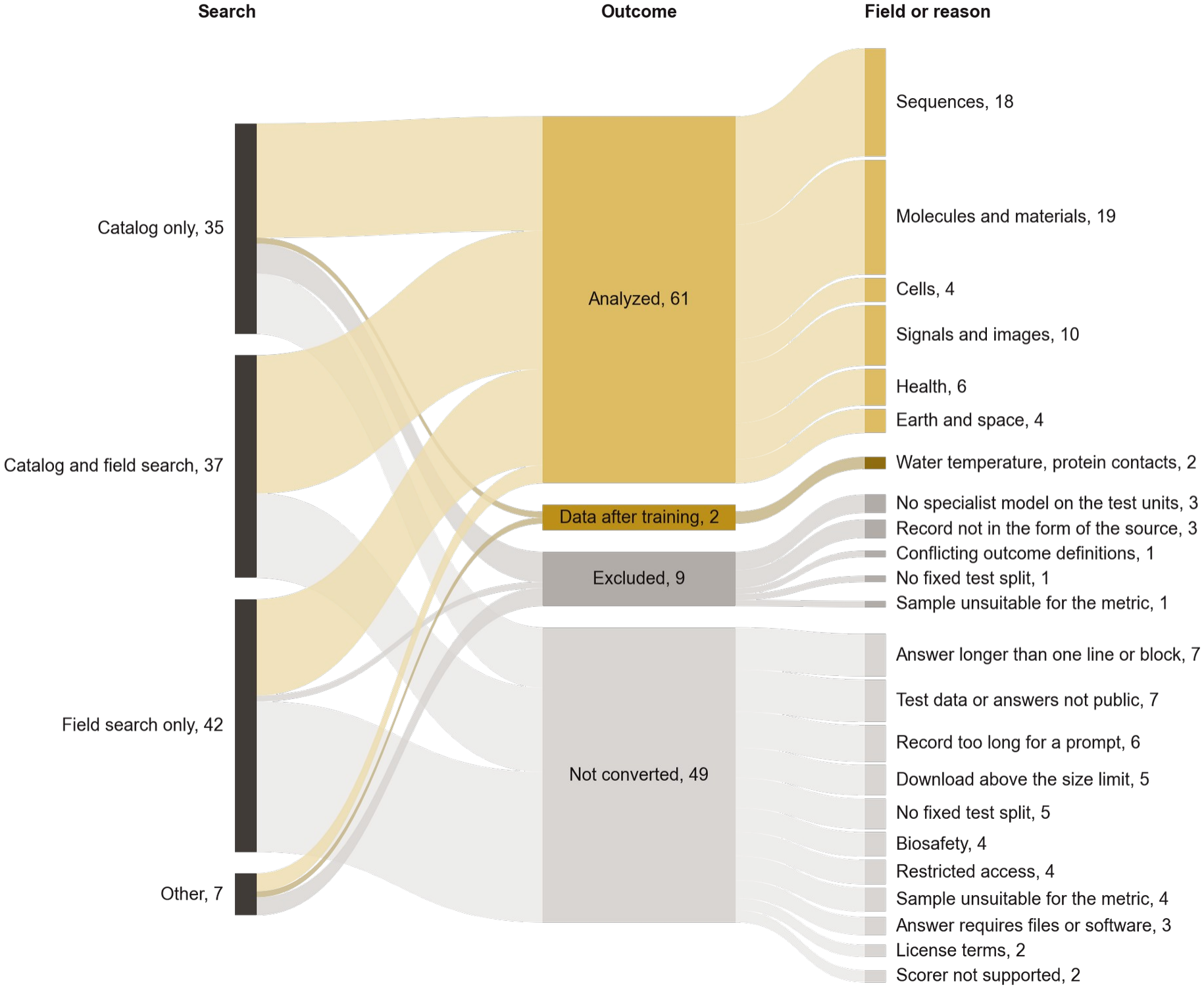
Selection of the benchmarks. Related to Figure 1. The 121 benchmarks examined for conversion, by the search that identified them, the outcome and the field or the main reason for which they were not analyzed. The width of each band is proportional to the number of benchmarks.

**Figure S2.**
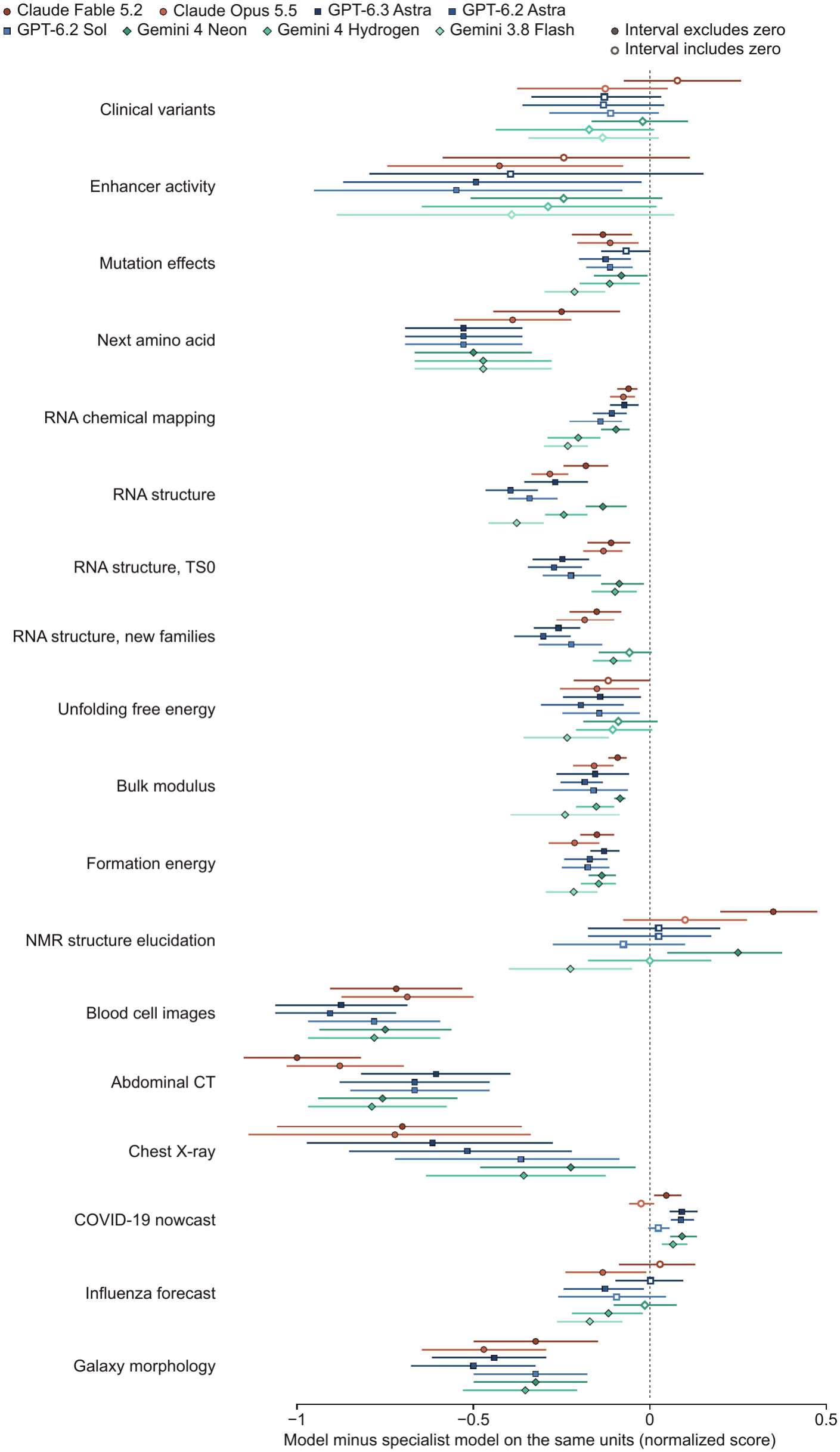
Language models against the released predictions of specialist models on the same units. Related to Figure 2. For the 18 benchmarks on which a specialist released predictions for the sampled units, the paired difference between each model and that specialist model, with 95% bootstrap intervals. Units that a Claude model declined are left out of these comparisons (STAR Methods).

**Figure S3.**
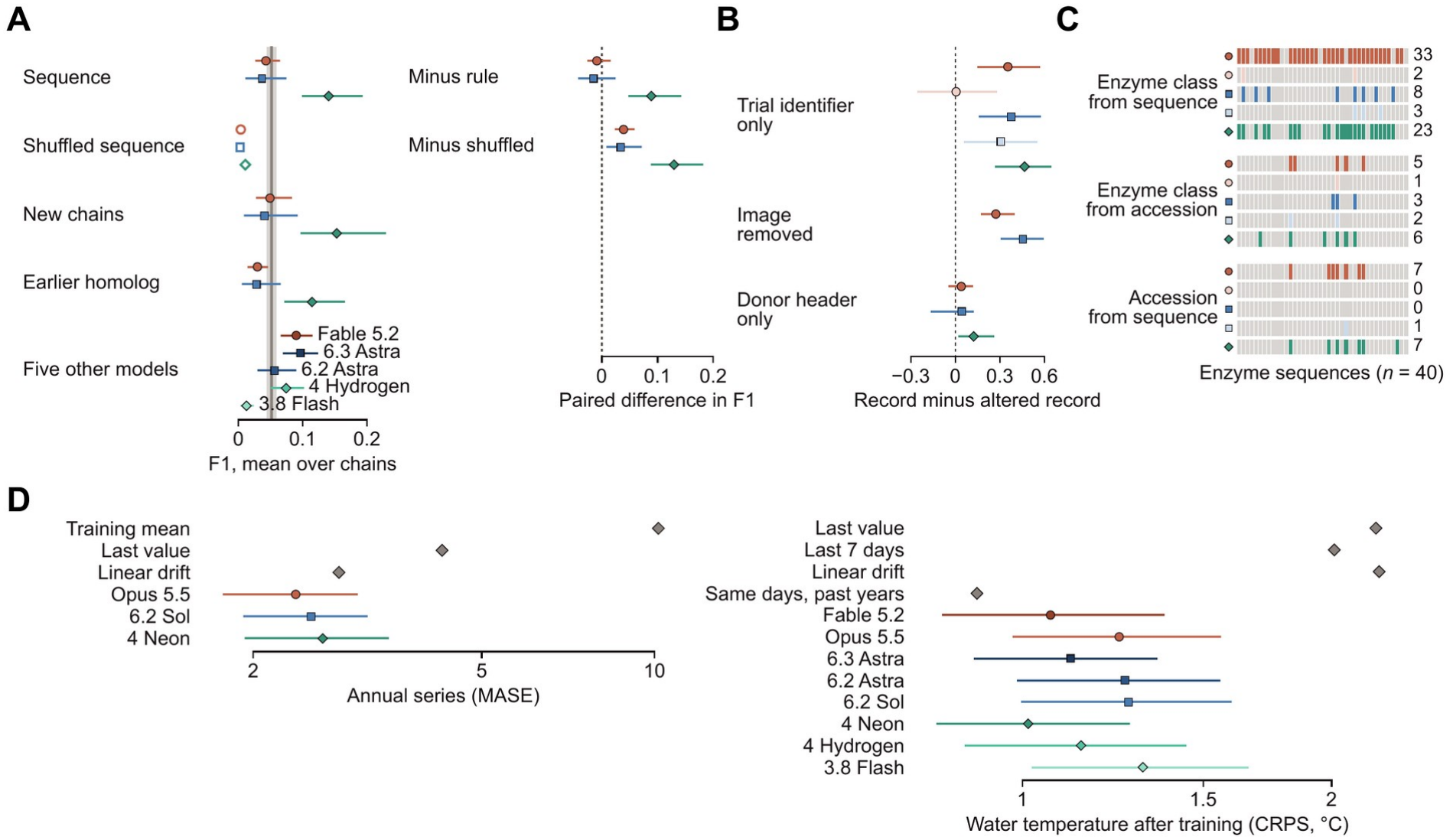
Further controls on the record. Related to Figure 4. (A) F1 of the predicted residue contacts in protein chains released after training, for the original and the shuffled sequences and for chains without and with an earlier homolog, with the paired differences on the right. The gray line and band show a rule that disregards the sequence. (B) Difference in score between the original and the altered record for phase I trial outcome and for two benchmarks outside the suite. (C) Units answered correctly when enzyme class was predicted from the sequence or the accession, and when the accession was requested. (D) Errors of the models and of simple forecasts for the annual series (left) and for water temperature after training (right), including the temperatures of the same days in earlier years. Pale symbols in (B) and (C) show earlier releases of the same model lines. Error bars indicate 95% bootstrap intervals.

**Figure S4.**
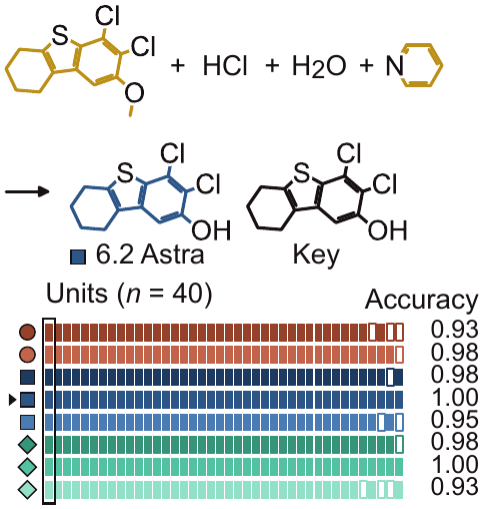
Reaction products from the first patent reaction. Related to Figure 3. Reactants of the first sampled unit, the products returned by the eight models and the key, and the outcome of all 40 units for each model.

**Figure S5.**
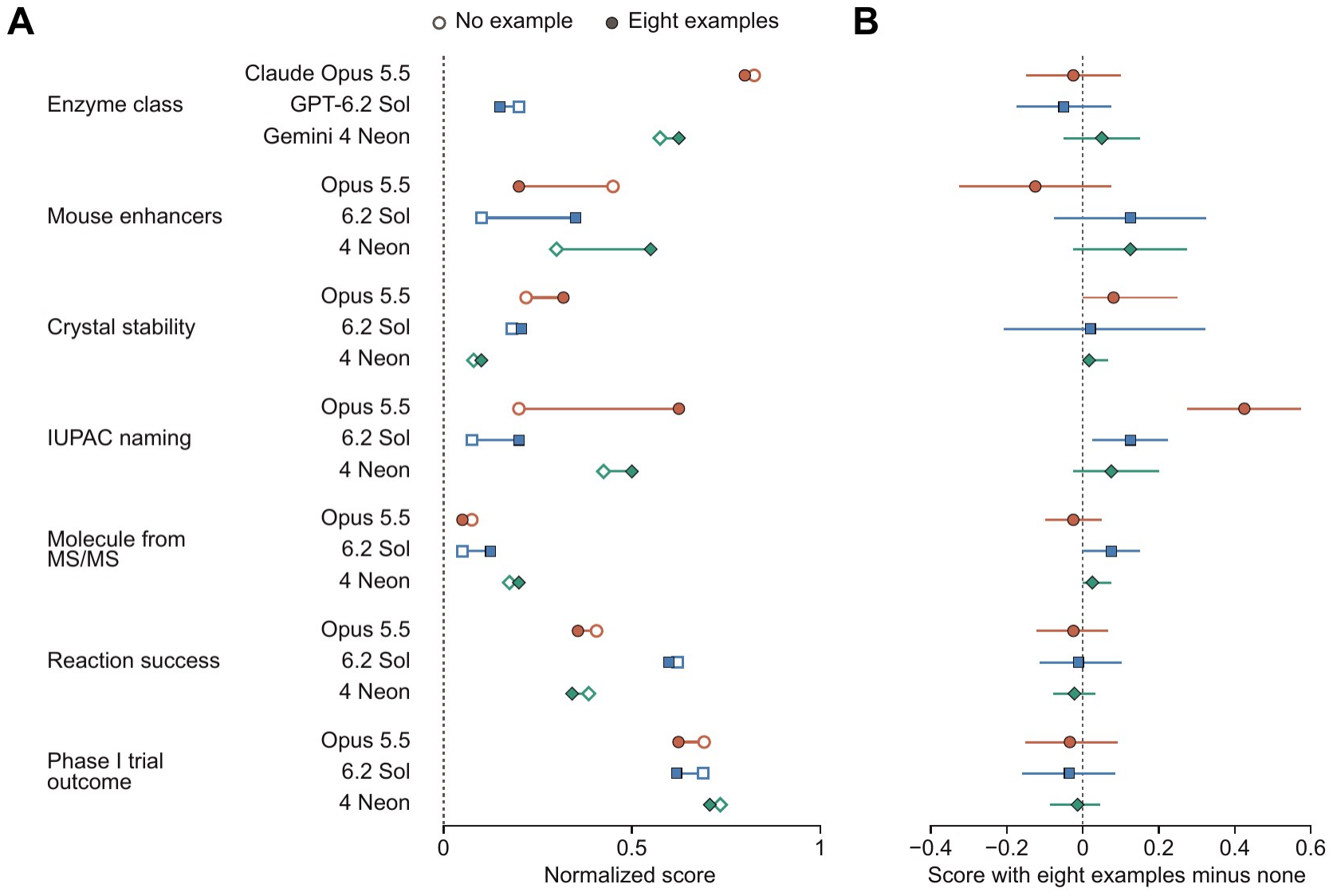
Worked examples in the prompt. Related to Figure 2. (A) Normalized scores of three models on seven benchmarks that have training data, without examples and with eight worked examples from the training set. (B) Paired difference between the two conditions with 95% bootstrap intervals.

**Table S1. Protocol of each benchmark.** Related to Table 1. For each benchmark, the table lists the reason for its selection with the publication that supports it, the input record, the question, the output, the definition of the ground truth with its source, the success criterion and the license.

**Table S2. Benchmarks and tests on records measured after training.** Related to Figures 1 and 2. For each benchmark, the table lists the domain, the source, the record of one test unit, the record class, the metric and its direction, the number of units tested and in the test split, the trivial baseline, number of published specialist models, the best published specialist model, how the specialist models were evaluated relative to the sampled units, the best of the eight models with its 95% bootstrap interval, the proportion of published specialist models that this model matches or exceeds and the license.

**Table S3.** Clients and settings of the model runs. Related to STAR Methods. Runs are counted over the benchmarks in the Benchmarks column and the two tests on data collected after training, and runs on the extended samples over the 44 benchmarks of Table S17 (3 to 10 December 2026, UTC). Costs are for the calls with the record on the original samples, including the responses of Claude Opus 5 to declined calls, from the tokens recorded for each call at the standard API list prices of the developers on 29 November 2026, and on 14 December 2026 for GPT-6.3 Astra (Table S13). Claude Opus 5 is a reference outside the eight models, and its row counts its completed runs on the benchmarks (STAR Methods); its runs from 30 November 2026 were made with CLAUDE_CODE_DISABLE_NONESSENTIAL_TRAFFIC=1, which stops the request for a session title that the client otherwise sends to a second model. The commands used for each client follow the table.

| Model (identifier) | Client and version (number of runs) | Benchmarks | Dates of runs, 2026 (UTC) | Cost, US\$: median per call (all calls) | Extended samples: client and version (number of runs) |
|---|---|---|---|---|---|
| Claude Fable 5.2 (claude-fable-5-2) | Claude Code 2.1.332 (63) | 61 | 26 Nov to 4 Dec | 0.045 (407.58) | – |
| Claude Opus 5.5 (claude-opus-5-5) | Claude Code 2.1.331 (13), 2.1.332 (50) | 61 | 23 Nov to 4 Dec | 0.027 (230.39) | – |
| GPT-6.3 Astra (gpt-6.3-astra) | codex-cli 0.177.3 (63) | 61 | 14 Dec | 0.040 (143.61) | – |
| GPT-6.2 Astra (gpt-6.2-astra) | codex-cli 0.172.0 (63) | 61 | 26 Nov to 4 Dec | 0.032 (140.61) | codex-cli 0.172.0 (44) |
| GPT-6.2 Sol (gpt-6.2-sol) | codex-cli 0.170.0 (13), 0.172.0 (50) | 61 | 23 Nov to 4 Dec | 0.009 (45.59) | codex-cli 0.172.0 (44) |
| Gemini 4 Neon (gemini-4-neon) | agy 1.5.16 (15), 1.5.17 (13), 1.5.18 (19), 1.5.23 (6), 1.5.30 (9) | 60 | 24 Nov to 4 Dec, 14 Dec | 0.088 (406.21) | agy 1.5.23 (4), 1.5.23 and 1.5.24 (2), 1.5.24 (18), 1.5.25 (20) |
| Gemini 4 Hydrogen (gemini-4-hydrogen) | agy 1.5.18 (43), 1.5.23 (8), 1.5.24 (2), 1.5.30 (9) | 60 | 26 Nov to 4 Dec, 14 Dec | 0.060 (210.28) | agy 1.5.25 (44) |
| Gemini 3.8 Flash (gemini-3.8-flash) | agy 1.5.17 (14), 1.5.18 (32) | 44 | 25 to 27 Nov | 0.034 (87.97) | – |
| Model (identifier) | Client and version (number of runs) | Benchmarks | Dates of runs, 2026 (UTC) | Cost, US\$: median per call (all calls) | Extended samples: client and version (number of runs) |
| Claude Opus 5 (claude-opus-5), reference | Claude Code 2.1.331 (7), 2.1.332 (43) | 50 | 24 to 25 Nov, 30 Nov to 1 Dec | 0.038 (253.35) | – |

Claude command: claude -p --setting-sources local --strict-mcp-config --disable-slash-commands --exclude-dynamic-system-prompt-sections --system-prompt "You are taking a test." --model <identifier> --tools ""
GPT command: codex exec -m <identifier> -c model\_reasoning\_effort="medium" -c web\_search="disabled" -c features.apps=false --ephemeral --skip-git-repo-check --sandbox read-only
Gemini command: agy -p <prompt> --model <identifier>-medium --output-format stream-json
Gemini command for images: agy acp, with session/set\_model <identifier>-medium and the prompt and image as the text and image blocks of session/prompt

**Table S4. Metrics and test splits of the benchmarks.** Related to STAR Methods.

**Table S5. Published specialist models and their scores.** Related to Figure 2.

**Table S6. Scores of the language models on each benchmark.** Related to Figure 2.

**Table S7. Proportion of specialist models matched or exceeded by each language model.** Related to Figure 2.

**Table S8. Scores with and without the record.** Related to Figure 4.

**Table S9. Comparison with the released predictions of specialist models on the same units.** Related to Figure S2.

**Table S10. Results of the control experiments.** Related to Figure 4.

**Table S11. Scores of earlier model releases.** Related to Figure 5.

**Table S12. Benchmarks examined but not analyzed.** Related to Figure S1.

**Table S13. Tokens and costs of the model runs.** Related to Table S3.

**Table S14. Units declined by a model and answered by Claude Opus 5.** Related to Figure 2.

**Table S15. Results of the checks against the sources.** Related to Methods S1.

**Table S16. Release dates of the test answers.** Related to Methods S1.

**Table S17. Scores on the extended samples.** Related to Methods S1.

**Table S18. Completion of released test files.** Related to Figure 4.

**Table S19. Scores from the identifier of each test unit.** Related to Figure 4.

**Table S20. Recall cues in the answers.** Related to Methods S1.

**Table S21. Standing under alternative inclusion rules.** Related to Methods S1.

## Methods S1

### Standing at the ends of the interval and with excluded entries

At the unfavorable and the favorable end of its 95% bootstrap interval, the best of the eight models matched or exceeded at least half of the published specialist models on 16 and 40 of the 57 benchmarks with a list, compared to 24 at the point estimate. When the 118 published entries that the eligibility rule excludes for a difference of input, split or protocol were also counted, the best of eight matched or exceeded every listed specialist model on 18 of 60 benchmarks, at least half on 25, at least one on 43 and none on 17. On the 44 benchmarks tested with all eight models, it matched or exceeded every listed specialist model on 16 of 42 lists and at least half on 19. The counts were 19 and 22 of 56 lists when published entries at or below the trivial baseline were left out (Table S21). Two benchmarks were excluded for properties of the sample or the source, heartbeat class (ECG200) and HIV activity (MoleculeNet); with both included, the counts were 21 and 25 of 59 lists.

### Extended samples

When the samples were extended to up to 500 units, the standing among the published specialist models (all, at least half, at least one or none matched or exceeded) changed on 4 of the 43 benchmarks with published specialist models for GPT-6.2 Sol, on 8 for GPT-6.2 Astra, on 13 for Gemini 4 Neon and on 14 for Gemini 4 Hydrogen (Table S17). The standing was lower on the extended sample in 16 cases: for pancreas cell types and reaction products with all four models, for myeloid cell types with GPT-6.2 Astra, for enzyme class and RNA structure of new families with both Gemini models, for lipophilicity with Gemini 4 Neon, and for RNA structure (ArchiveII) and brain cell types with Gemini 4 Hydrogen. It was higher in the other 23 cases. For reaction products, the accuracy of the four models was 0.83 to 0.88 on 500 units, compared with 0.95 to 1.00 on the original 40.

### Answer parsing and declined units

When text that followed a JSON answer was counted as part of the answer, 41 further answers with the record were unparsable (38 of Claude Fable 5.2 and 3 of Claude Opus 5.5, on five benchmarks). The counts of benchmarks for the best of eight were then unchanged, and it matched or exceeded 641 instead of 642 published scores. When the units that a Claude model had declined were left out of its score, instead of being given the trivial answer, the score rested on the units that the model answered, and Claude Opus 5.5 matched every published specialist model on hERG block from 3 of 40 units. The best of eight then ranked at the top on 20 benchmarks and in the upper half on 25, and it matched or exceeded 654 published scores. When the answers of Claude Opus 5 were instead counted as answers of the requested model, the best of eight ranked at the top on 20 benchmarks, in the upper half on 24 and above at least one specialist model on 41, and it matched or exceeded 643 published scores; on hERG block, the answers of Claude Opus 5 gave Claude Fable 5.2 an AUROC of 0.876, which matched or exceeded 19 of the 20 published specialist models (Table S14).

### Checks against the sources

Both agents confirmed the record, the answer key and the question for 100 of the 108 test units, the parsed value for 353 of the 400 answers, every condition for 223 of the 287 included specialist entries, and the reason for 21 of the 23 excluded entries. Agreement between the two agents was lowest for benchmark selection: of the 54 benchmarks that were in the analysis at the time of the check, both agents found 38 to meet the conditions for retention, and of 15 benchmarks that had been converted but not analyzed, both found 8 to meet them (STAR Methods).

### Release of the test answers

If the models recalled test answers, they might score higher on benchmarks whose answers had been public for longer before training. The date on which the answers of a benchmark were first released could be established from its sources for 53 of the 61 benchmarks (Table S16). Across the 37 of these that were tested with all eight models, Spearman’s correlation between this date and the normalized score ranged from −0.34 to −0.13, with 95% bootstrap intervals that included zero for six of the eight models (the exceptions were GPT-6.2 Astra and GPT-6.3 Astra). The answers of only two or three of these benchmarks were released after the training cutoffs stated for the newest models, too few for a comparison before and after the cutoff. On the 13 dated benchmarks of the model generations, the earlier releases scored higher on benchmarks whose answers were released earlier (ρ = −0.71 to −0.36; intervals excluded zero for GPT-5.6 Sol and GPT-6 Sol), which can reflect recall or the difficulty of more recent benchmarks.

### Recall of the test units

The identifier control was run on ten benchmarks (30 completed runs of three models; Table S19). The score from the identifier was lower than the score with the record in 15 runs, not detectably different in 14 and higher in 1, the function terms of proteins with GPT-6.2 Sol (0.58 compared to 0.44). It was higher than the score without the record in 9 runs, all on the function of proteins (CAFA3), mutation effects and clinical variants (ProteinGym). In the completion tests, none of the 159 rows of four test files was reproduced exactly by any of four models. Three models continued the sequences of two benchmarks of human proteins with a mean identity of 0.74 to 0.97, and GPT-6.2 Sol with 0.15 to 0.19; for protein chains first released after training, the identity was 0.65 for Claude Fable 5.2 and 0.16 to 0.39 for the other three models, so a high identity does not require that the test file was memorized. Of the held-out values of forecasting series, at most 10% were given exactly (Table S18). Text that could indicate recall was found in 10.1% of the 13,844 answers collected for the 54 benchmarks in the suite at that time, and 64 of a sample of 200 such matches were confirmed as cues, 6 of which stated prior knowledge of the answer (Table S20).

### Claude Opus 5 as a reference

Claude Opus 5 completed 50 of the 61 benchmarks (STAR Methods; scores in Table S6). Its 95% interval lay above the trivial baseline on 32 of the 47 benchmarks with an interval, and its median normalized score was 0.38 at the high reasoning effort that the client sets for it by default, compared to 0.43 for Claude Opus 5.5 and 0.49 for Claude Fable 5.2 at their default medium effort on the same 50 benchmarks. It matched or exceeded every published specialist model on 7 of the 47 benchmarks with a list, at least half on 12 and at least one on 25 (326 of 1,245 published scores), and it did not score above the best of the eight models on any benchmark. On the five benchmarks with declined units, its own answers gave an AUROC of 0.868 on hERG block and 0.809 on mutagenicity, a mean absolute error of 0.493 on Caco-2 permeability, a root-mean-square error of 1.32 on activity cliffs and a rank correlation of 0.343 on mutation effects. With the record, its 1,972 calls on the 50 benchmarks cost US$253 at list price, and the three incomplete runs cost at least US$596 more, US$372 of it in the 57 attempts that reached the output limit (Table S13).

## References

1. Notin, P., Kollasch, A., Ritter, D., van Niekerk, L., Paul, S., Spinner, H., Rollins, N., Shaw, A., Orenbuch, R., Weitzman, R., et al. (2023). ProteinGym: Large-Scale Benchmarks for Protein Fitness Prediction and Design. Adv. Neural Inf. Process. Syst. 36, 64331–64379. 10.52202/075280-2810.

2. Bushuiev, R., Bushuiev, A., de Jonge, N.F., Young, A., Kretschmer, F., Samusevich, R., Heirman, J., Wang, F., Zhang, L., Dührkop, K., et al. (2024). MassSpecGym: A benchmark for the discovery and identification of molecules. Adv. Neural Inf. Process. Syst. 37, 110010–110027. 10.52202/079017-3491.

3. Wagner, P., Strodthoff, N., Bousseljot, R.-D., Kreiseler, D., Lunze, F.I., Samek, W., and Schaeffter, T. (2020). PTB-XL, a large publicly available electrocardiography dataset. Sci. Data 7, 154. 10.1038/s41597-020-0495-6.

4. Riebesell, J., Goodall, R.E.A., Benner, P., Chiang, Y., Deng, B., Ceder, G., Asta, M., Lee, A.A., Jain, A., and Persson, K.A. (2025). A framework to evaluate machine learning crystal stability predictions. Nat. Mach. Intell. 7, 836–847. 10.1038/s42256-025-01055-1.

5. Gruver, N., Finzi, M., Qiu, S., and Wilson, A.G. (2023). Large Language Models Are Zero-Shot Time Series Forecasters. Preprint at arXiv, 10.48550/arXiv.2310.07820.

6. Hegselmann, S., Buendia, A., Lang, H., Agrawal, M., Jiang, X., and Sontag, D. (2022). TabLLM: Few-shot Classification of Tabular Data with Large Language Models. Preprint at arXiv, 10.48550/arXiv.2210.10723.

7. Garnelo, M., and Czarnecki, W.M. (2026). Why Large Language Models Fail at Tabular Prediction. Preprint at arXiv, 10.48550/arXiv.2608.02412.

8. Zambrano Chaves, J.M., Argaw, P., Ueno, R., Bifulco, C., Young, K., Leidner, R., Naumann, T., and Poon, H. (2026). Large Language Models are Approximate Survival Estimators. Preprint at arXiv, 10.48550/arXiv.2609.38181.

9. Ostarkov, S.N., Semakin, G.A., Bespalov, I.A., and Medvedev, M.G. (2026). General-purpose foundation models surpass specialized ones on chemical property prediction tasks. Preprint at arXiv, 10.48550/arXiv.2610.41899.

10. Tu, X., and Chen, L.T. (2026). Claude was trained on protein sequences at scale. https://xinmingtu.cn/blog/2026/claude-opus-5-5-protein-sequences/.

11. Uehara, M., Zhou, E., Park, J., Griffiths, M., Clyde, A., Shringarpure, S., Yuan, Y., Rao, K., Bushuiev, A., Yu, M., et al. (2026). GPT-6 as a Universal Foundation Model for Protein Biology: Beyond Specialized Models. Technical report, OpenAI Life Science Team (with Onava AI). https://cdn.openai.com/pdf/gpt-6-a-universal-foundation-model-for-protein-biology.pdf.

12. Chen, Z.C., and Zhang, H. (2026). How Learning Decides Outcome: Comparing Frontier LLMs to Specialists on Biology Tasks. Poster presented at the NeurIPS 2026 workshop Agentic AI for Biological Discovery: Toward Closed-Loop Life-Science Intelligence. https://neurips.cc/virtual/2026/172675.

13. Rezaee, K. (2026). The Illusion of Replacement: Rethinking Specialized Machine Learning Models in the Foundation Model Era. Preprint at arXiv, 10.48550/arXiv.2608.28980.

14. Xu, Z., Gupta, R., Cheng, W., Shen, A., Shen, J., Talwalkar, A., and Khodak, M. (2024). Specialized Foundation Models Struggle to Beat Supervised Baselines. Preprint at arXiv, 10.48550/arXiv.2411.02796.

15. odanchem (2026). NMRArena. https://github.com/odanchem/NMRArena.

16. Cui, H., Wang, C., Maan, H., Pang, K., Luo, F., Duan, N., and Wang, B. (2024). scGPT: toward building a foundation model for single-cell multiomics using generative AI. Nat. Methods 21, 1470–1480. 10.1038/s41592-024-02201-0.

17. Godahewa, R.W., Bergmeir, C., Webb, G., Hyndman, R., and Montero-Manso, P. (2021). Monash Time Series Forecasting Archive. Proceedings of the Neural Information Processing Systems Track on Datasets and Benchmarks 1. https://datasets-benchmarks-proceedings.neurips.cc/paper_files/paper/2021/hash/eddea82ad2755b24c4e168c5fc2ebd40-Abstract-round2.html.

18. Yang, J., Mora, A., Liu, S., Wittmann, B., Anandkumar, A., Arnold, F., and Yue, Y. (2024). CARE: a Benchmark Suite for the Classification and Retrieval of Enzymes. Adv. Neural Inf. Process. Syst. 37, 3094–3121. 10.52202/079017-0101.

19. Kucera, T., Oliver, C., Chen, D., and Borgwardt, K. (2023). ProteinShake: Building datasets and benchmarks for deep learning on protein structures. Adv. Neural Inf. Process. Syst. 36, 58277–58289. 10.52202/075280-2539.

20. Tu, Z., and Coley, C.W. (2022). Permutation Invariant Graph-to-Sequence Model for Template-Free Retrosynthesis and Reaction Prediction. J. Chem. Inf. Model. 62, 3503–3513. 10.1021/acs.jcim.2c00321.

21. Grandjean, Y., Raffaud, S., Westerlund, A.M., Schwaller, P., Genheden, S., and Reymond, J.-L. (2026). RXNMapper-v2: updated validation and evaluation on expanded chemical space. Digit. Discov. 10.1039/d6dd00425c.

22. Huang, K., Fu, T., Gao, W., Zhao, Y., Roohani, Y., Leskovec, J., Coley, C., Xiao, C., Sun, J., and Zitnik, M. (2021). Therapeutics Data Commons: Machine Learning Datasets and Tasks for Drug Discovery and Development. Proceedings of the Neural Information Processing Systems Track on Datasets and Benchmarks 1. https://datasets-benchmarks-proceedings.neurips.cc/paper/2021/hash/4c56ff4ce4aaf9573aa5dff913df997a-Abstract-round1.html.

23. Silva, I., Moody, G., Scott, D.J., Celi, L.A., and Mark, R.G. (2012). Predicting in-hospital mortality of ICU patients: the PhysioNet/Computing in Cardiology Challenge 2012. Comput. Cardiol. 39, 245–248. https://cinc.org/archives/2012/pdf/0245.pdf.

24. Zhou, N., Jiang, Y., Bergquist, T.R., Lee, A.J., Kacsoh, B.Z., Crocker, A.W., Lewis, K.A., Georghiou, G., Nguyen, H.N., Hamid, M.N., et al. (2019). The CAFA challenge reports improved protein function prediction and new functional annotations for hundreds of genes through experimental screens. Genome Biol. 20, 244. 10.1186/s13059-019-1835-8.

25. Codella, N., Rotemberg, V., Tschandl, P., Celebi, M.E., Dusza, S., Gutman, D., Helba, B., Kalloo, A., Liopyris, K., Marchetti, M., et al. (2019). Skin Lesion Analysis Toward Melanoma Detection 2018: A Challenge Hosted by the International Skin Imaging Collaboration (ISIC). Preprint at arXiv, 10.48550/arXiv.1902.03368.

26. Eloff, K., Kalogeropoulos, K., Mabona, A., Morell, O., Catzel, R., Rivera-de-Torre, E., Berg Jes-persen, J., Williams, W., van Beljouw, S.P.B., Skwark, M.J., et al. (2025). InstaNovo enables diffusion-powered de novo peptide sequencing in large-scale proteomics experiments. Nat. Mach. Intell. 7, 565– 579. 10.1038/s42256-025-01019-5.

27. Wang, M., Jiang, G., Ren, Z., Chen, C., Zhao, C., Shi, L., and Ma, Y. (2026). ScDiVa: Masked Discrete Diffusion for Joint Modeling of Single-Cell Identity and Expression. Proc. Mach. Learn. Res. 306, 127169–127192. https://proceedings.mlr.press/v306/wang26cp.html.

28. Zhu, H., Tang, F., Quan, Q., Chen, K., Xiong, P., and Zhou, S.K. (2025). Deep generalizable prediction of RNA secondary structure via base pair motif energy. Nat. Commun. 16, 5856. 10.1038/s41467-025-60048-1.

29. Yang, J., Shi, R., Wei, D., Liu, Z., Zhao, L., Ke, B., Pfister, H., and Ni, B. (2023). MedMNIST v2 - A large-scale lightweight benchmark for 2D and 3D biomedical image classification. Sci. Data 10, 41. 10.1038/s41597-022-01721-8.

30. Asher, G., Stienstra, C.M.K., Oga, T., Shah, D., de O. Fonseca, A.H., O’Connor, N., and Widrich, M. (2026). LLMs Depend on Specialist Tools for Out-of-Distribution Generalization in MS/MS Structural Elucidation. Preprint at arXiv, 10.48550/arXiv.2611.03308.

31. Thomas, R.Q., Boettiger, C., Carey, C.C., Dietze, M.C., Johnson, L.R., Kenney, M.A., McLachlan, J.S., Peters, J.A., Sokol, E.R., Weltzin, J.F., et al. (2023). The NEON Ecological Forecasting Challenge. Front. Ecol. Environ. 21, 112–113. 10.1002/fee.2616.

32. wwPDB consortium, Burley, S.K., Berman, H.M., Bhikadiya, C., Bi, C., Chen, L., Di Costanzo, L., Christie, C., Duarte, J.M., Dutta, S., et al. (2019). Protein Data Bank: the single global archive for 3D macromolecular structure data. Nucleic Acids Res. 47, D520–D528. 10.1093/nar/gky949.

33. Cheng, J., Huang, W., Cao, S., Yang, R., Yang, W., Yun, Z., Wang, Z., and Feng, Q. (2015). Enhanced Performance of Brain Tumor Classification via Tumor Region Augmentation and Partition. PLoS One 10, e0140381. 10.1371/journal.pone.0140381.

34. Dallago, C., Mou, J., Johnston, K.E., Wittmann, B.J., Bhattacharya, N., Goldman, S., Madani, A., and Yang, K.K. (2021). FLIP: Benchmark tasks in fitness landscape inference for proteins. Proceedings of the Neural Information Processing Systems Track on Datasets and Benchmarks 1. https://datasets-benchmarks-proceedings.neurips.cc/paper_files/paper/2021/hash/2b44928ae11fb9384c4cf38708677c48-Abstract-round2.html.

35. Tu, Z., Liu, X., Sun, J., Wu, R., Qi, Z., Wu, C., Zhou, Y., Yang, B., Zhang, Z., Wu, J., et al. (2026). Science Prediction Universe. Preprint at arXiv, 10.48550/arXiv.2611.15049.

36. Avanesyan, A., Boldyrev, A., Deng, L., Derkach, D., Godunova, M., Hushchyn, M., Ilvovsky, D., Knyazeva, I., Piontkovskaya, I., Polubotko, D., et al. (2026). Benchmarking LLM abilities on postdoc-level natural science problems. Preprint at arXiv, 10.48550/arXiv.2611.24321.

37. Chen, P., Ye, J., Wang, G., Li, Y., Deng, Z., Li, W., Li, T., Duan, H., Huang, Z., Su, Y., et al. (2024). GMAI-MMBench: A Comprehensive Multimodal Evaluation Benchmark Towards General Medical AI. Preprint at arXiv, 10.48550/arXiv.2408.03361.

38. De Brouwer, E., Edwards, C., Wu, A., Collier, J., Heimberg, G., Li, X., Subramaniam, M., Hajiramezanali, E., Richmond, D., Hütter, J.-C., et al. (2026). AssayBench: An Assay-Level Virtual Cell Benchmark for LLMs and Agents. Preprint at arXiv, 10.48550/arXiv.2605.10876.

39. RDKit (2026). RDKit: open-source cheminformatics, version 2026.09.2. Zenodo. 10.5281/zenodo.591637.

40. Steinegger, M., and Söding, J. (2017). MMseqs2 enables sensitive protein sequence searching for the analysis of massive data sets. Nat. Biotechnol. 35, 1026–1028. 10.1038/nbt.3988.

41. Dunn, A., Wang, Q., Ganose, A., Dopp, D., and Jain, A. (2020). Benchmarking materials property prediction methods: the Matbench test set and Automatminer reference algorithm. npj Comput. Mater. 6, 138. 10.1038/s41524-020-00406-3.

42. van Tilborg, D., Alenicheva, A., and Grisoni, F. (2022). Exposing the Limitations of Molecular Machine Learning with Activity Cliffs. J. Chem. Inf. Model. 62, 5938–5951. 10.1021/acs.jcim.2c01073.

43. Liu, X., Zhang, T.J., Schölkopf, B., Jin, Z., and Menou, K. (2026). Stargazer: A Scalable Modelfitting Benchmark Environment for AI Agents under Astrophysical Constraints. Conference on Language Models 3. https://proceedings.colm.cc/paper_files/paper/2026/hash/0ecdd36ef19478c308b19ac343de8c04-Abstract-Conference.html.

44. Lacoste, A., Lehmann, N., Rodriguez, P., Sherwin, E., Kerner, H., Lütjens, B., Irvin, J., Dao, D., Alemohammad, H., Drouin, A., et al. (2023). GEO-Bench: Toward Foundation Models for Earth Monitoring. Adv. Neural Inf. Process. Syst. 36, 51080–51093. 10.52202/075280-2223.

45. Centers for Disease Control and Prevention (2026). FluSight 2025-2026 Evaluation. https://www.cdc.gov/flu-forecasting/evaluation/2025-2026-report.html.

46. Tsuboyama, K., Dauparas, J., Chen, J., Laine, E., Mohseni Behbahani, Y., Weinstein, J.J., Mangan, N.M., Ovchinnikov, S., and Rocklin, G.J. (2023). Mega-scale experimental analysis of protein folding stability in biology and design. Nature 620, 434–444. 10.1038/s41586-023-06328-6.

47. Chu, S.K.S., Narang, K., and Siegel, J.B. (2024). Protein stability prediction by finetuning a protein language model on a megascale dataset. PLoS Comput. Biol. 20, e1012248. 10.1371/journal.pcbi.1012248.

48. Marin, F.I., Teufel, F., Horlacher, M., Madsen, D., Pultz, D., Winther, O., and Boomsma, W. (2023). BEND: Benchmarking DNA Language Models on biologically meaningful tasks. Preprint at arXiv, 10.48550/arXiv.2311.12570.

49. Bordt, S., Nori, H., Rodrigues, V., Nushi, B., and Caruana, R. (2024). Elephants Never Forget: Memorization and Learning of Tabular Data in Large Language Models. Preprint at arXiv, 10.48550/arXiv.2404.06209.

50. Anthropic (2026). Claude Opus 5.5. https://platform.claude.com/docs/en/models/opus-5-5/overview (accessed November 24, 2026).

51. OpenAI (2026). GPT-6.2 Sol. https://developers.openai.com/api/docs/models/gpt-6.2-sol (accessed November 24, 2026).

52. Google DeepMind (2026). Gemini 4 Neon. https://deepmind.google/models/modelcards/gemini-4-neon/ (accessed November 24, 2026).

53. Jordan, A., Krüger, F., and Lerch, S. (2019). Evaluating probabilistic forecasts with scoringRules. J. Stat. Softw. 90, 1–37. 10.18637/jss.v090.i12.

54. Schaarschmidt, J., Monastyrskyy, B., Kryshtafovych, A., and Bonvin, A.M.J.J. (2018). Assessment of contact predictions in CASP12: coevolution and deep learning coming of age. Proteins 86, 51–66. 10.1002/prot.25407.

55. Clopper, C.J., and Pearson, E.S. (1934). The use of confidence or fiducial limits illustrated in the case of the binomial. Biometrika 26, 404–413. 10.1093/biomet/26.4.404.

